# Uncertainty-Aware Discovery of Significant Evolutionary Trajectories in Tumor Multi-Phylogenies

**DOI:** 10.64898/2026.12.23.776331

**Authors:** Umberto Bianchin, Leonardo Pellegrina, Fabio Vandin

## Abstract

Tumors evolve through an evolutionary process, where somatic alterations accumulate during disease progression. The orderings of alterations that recur across patients provide insights into cancer progression. Such orderings are obtained through the analysis of phylogenetic tumor trees, which are reconstructed from sequencing data. However, phylogenetic inference rarely determines the history of a tumor uniquely, due to the intrinsic uncertainty of the data, and instead returns a set of candidate trees for each patient. Nonetheless, currently available methods for discovering significant trajectories commit to one tree per patient.

We present MAESTRI (Multi-phylogeny-Aware Extraction of Significant TRajectorIes), which discovers significantly conserved evolutionary trajectories from weighted sets of candidate trees, where weights reflect the reconstruction confidence. Unlike current methods, MAESTRI identifies frequent trajectories by taking into account the weighted sets of trees of patients. Moreover, MAESTRI leverages a novel null model explicitly capturing patient-level dependencies among phylogenies, while adjusting for false discoveries with resampling-based approaches. When evaluated on synthetic data, MAESTRI controls false discoveries, while available methods consistently report them. We also apply MAESTRI to a breast cancer cohort of 1315 patients and 37,809 candidate trees and to TRACERx lung cancer data. The results show that committing to one tree leads to false discoveries and missed trajectories, which are instead identified by MAESTRI.

## 1 Introduction

Tumors evolve by accumulating somatic alterations, and the order in which these alterations arise informs how the disease progresses [32,15]. The availability of multi-region and single-cell sequencing data provides the opportunity to study tumor evolution [12]. In fact, several recent phylogeny inference methods have been developed to reconstruct, for each patient, a *tumor phylogeny*, that is, a rooted tree whose nodes are clones and whose edges record the order in which alterations were acquired [36]. Although every tumor evolves independently, patients share constraints and orderings among somatic alterations that correlate with morphology, drug response, and clinical outcome [22,13,5]. Identifying evolutionary patterns that recur across a cohort is therefore a central problem in the study of cancer evolution.

MASTRO [33] is a recently introduced algorithm to address this problem. MASTRO enumerates all frequent *evolutionary trajectories*, that is, patterns of ancestry, co-occurrence in a clone, and clonal exclusivity among alterations, that recur in at least a given number of patients, and it assesses their statistical significance with a conditional test corrected for multiple hypothesis testing. However, MASTRO requires each patient to be described by a single tree. This setting is rarely encountered in practice: the intrinsic uncertainty of sequencing data typically does not allow one to determine the branching structure of a tumor’s evolution uniquely; inference tools thus return a *set* of candidate trees consistent with the data [9,21,8]. Committing to one tree per patient discards this uncertainty and may lead to significant errors in downstream tasks, including the identification of evolutionary trajectories.

In this paper we present MAESTRI (Multi-phylogeny-Aware Extraction of Significant TRajectorIes), a method for the discovery of significant evolutionary trajectories from sets of candidate trees, representing the outcome of tumor evolution inference for a cohort of patients (Fig. 1). MAESTRI takes as input a weighted set of trees for each patient, where the weights reflect the confidence of the reconstruction, and produces as output all maximal trajectories whose support reaches a threshold *σ* set by the user. MAESTRI does not commit to one tree per patient, as the support of a trajectory depends on the overall weight of trees of each patient that contain it. MAESTRI assesses the significance of each trajectory with a novel null model that preserves the dependencies among the alterations of a patient, capturing the fact that alternative phylogenies are not independent observations of the underlying evolutionary process. It computes the null distribution of the trajectory support exactly and controls the Family-Wise Error Rate (FWER), that is, the probability of reporting at least one false discovery, with Westfall-Young (WY) resampling [43].

**Fig. 1.**
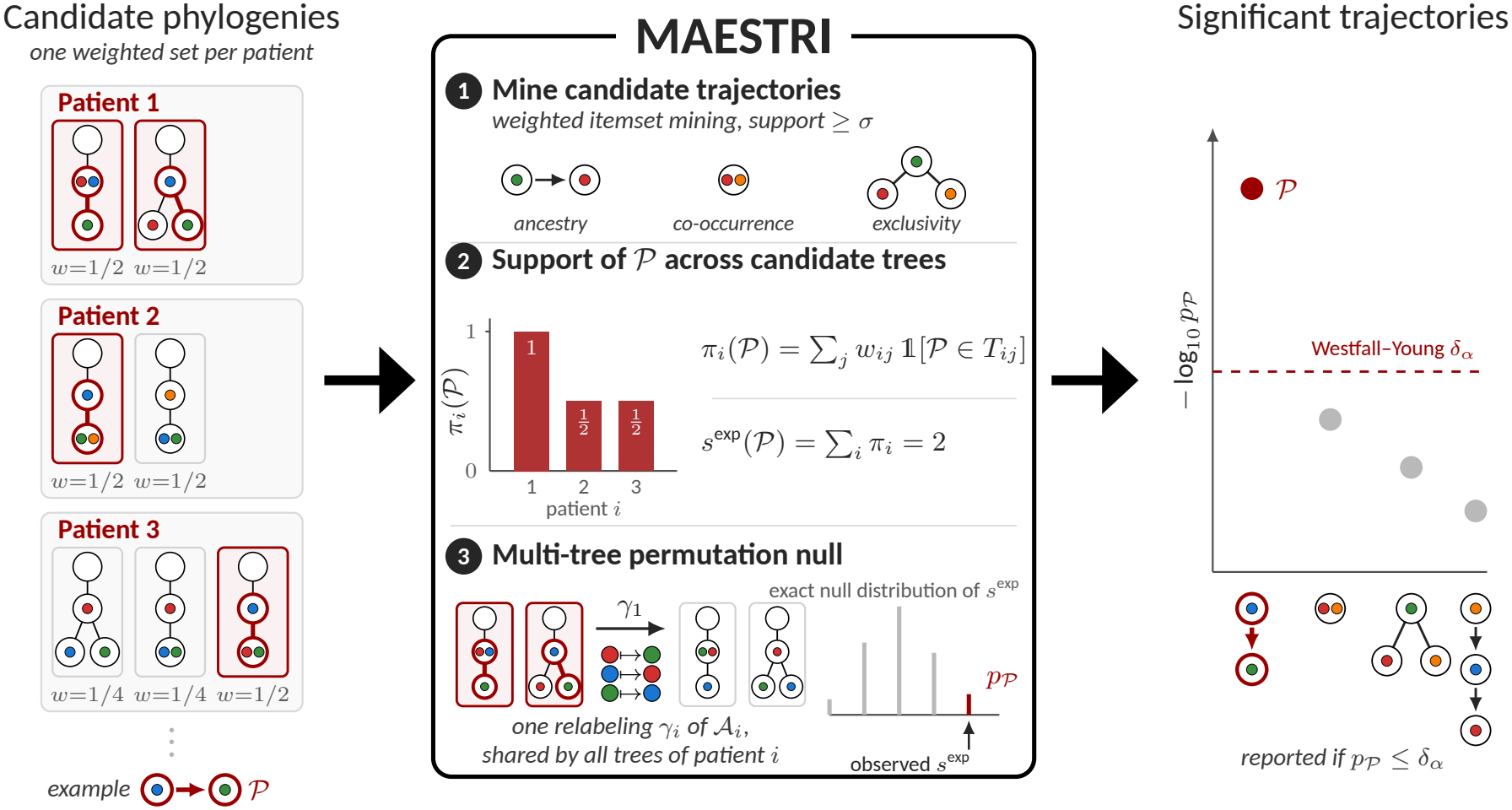
Overview of MAESTRI. The input is a weighted set of candidate trees per patient (left), where colored circles inside nodes are alterations. The trees containing the example trajectory *P* (blue alteration, followed by the green alteration) are outlined. MAESTRI mines all trajectories with support ≥ *σ* (step 1). A trajectory contains any number of alterations and describes any of the following relations among them, i.e., ancestry, clonal co-occurrence, and exclusivity. The score *π*_*i*_ (*P*) quantifies the total weight of the trees of the *i*-th patient that contain *P*. The expected support *s*^exp^ (*P*) is defined as the sum of *π*_*i*_ (P) over the cohort (step 2). We evaluate the significance of *s*^exp^ (*P*) by comparing it with the null distribution obtained by drawing one relabeling *γ*_*i*_ of the alterations of each patient and applying it to all of that patient’s trees (step 3). The multiple-testing corrected threshold *δ*_*α*_ is computed with WY resampling; the trajectories whose *p*-value is ≤ *δ*_*α*_ are reported as significant (right).

### Our contributions

Our contributions are the following.

- We generalize the frequent maximal trajectory problem of [33] to weighted sets of candidate trees, and define a corresponding *expected support* as the total weight of the trees that contain the trajectory. We show that mining all frequent maximal trajectories can be performed by solving the weighted frequent itemset mining problem.
- We define a null model that draws a single relabeling of alterations per patient and applies it coherently to all of that patient’s trees. Therefore, our model treats the trees of each patient as a set of correlated reconstructions of the same evolutionary process, rather than as independent observations. We show how to compute the exact null distribution of each patient’s score and convolve these distributions across patients. Moreover, we control the FWER with WY resampling.
- We design MAESTRI, a method for the discovery of significant evolutionary trajectories from sets of candidate trees, representing the outcome of tumor evolution inference for a cohort of patients. MAESTRI finds all maximal trajectories with *expected support* above a user-provided threshold *σ*, and reports statistically significant trajectories using our novel null model tailored to the sets of trees setting. Our implementation of MAESTRI is available at https://github.com/umberto-bianchin/MAESTRI.
- We perform an extensive evaluation on synthetic and cancer data. The results on synthetic data show the impact of the three main features that distinguish MAESTRI from previous methods: each of them is crucial to avoid inconsistencies and misleading results. Moreover, we show that MAESTRI properly controls the FWER. The results on two cancer cohorts show that the significant trajectories reported by MAESTRI are different from the ones of previous methods, with several trajectories reported by previous methods and not by MAESTRI that are not well-supported by the data. Moreover, the trajectories found by MAESTRI are in agreement with the current understanding of tumor evolution.

## 2 Related work

Methods for identifying recurrent evolutionary patterns from tumor phylogenies differ in the pattern they model and in how they treat phylogenetic uncertainty. Pairwise tests such as GeneAccord [26] detect pairs of alterations that co-occur or exclude each other, but miss higher-order branched patterns. REVOLVER [5] and HINTRA [25] cluster patients by shared evolutionary routes; CONETT [19] and RECAP [6] summarize a cohort in a consensus tree; TreeMHN [29] fits a single Mutual Hazard Network over the cohort. These methods describe the cohort with one global model rather than finding multiple trajectories observed in subgroups of patients. PhyloStage [4] works at the level of pathways and, like RECAP, takes a set of candidate trees per patient, but it selects one representative tree per patient during optimization.

MASTRO [33] enumerates all conserved trajectories of any shape and tests each of them, but requires every patient to be described by a single tree. It reduces trajectory enumeration to frequent itemset mining [1,18], which can be solved efficiently, e.g., with the LCM algorithm [42]. To account for multiple hypothesis testing while preserving high statistical power, it employs resampling to bound the FWER [43,30] and estimate the False Discovery Rate (FDR) [41].

POTTR [24] is a recently introduced poset-based method to identify recurrent evolutionary patterns from tumor trees, where each patient may have multiple trees. It represents ancestry relationships between mutations with incomplete partially ordered sets, and finds recurrent trajectories as the largest incomplete subposet shared by at least *k* input trees of distinct patients, using Integer Linear Programming (ILP). There are three main design choices that distinguish MAESTRI from POTTR. First, POTTR selects one tree per patient during optimization, with the aim of maximizing the number of patients for whom at least one of their trees contains a given trajectory. Therefore, POTTR ignores the uncertainty in the phylogeny reconstruction, which is quantified by the tree weights: a trajectory may be reported as frequent even if it is supported by a set of trees with overall low confidence. Instead, MAESTRI preserves the full set of weighted trees and evaluates the frequency of each trajectory accordingly, without committing to one individual tree per patient. Second, the two methods use different statistical tests to assess the significance of a trajectory. POTTR applies the test introduced by MASTRO for the setting of a single tree for each patient. More precisely, POTTR evaluates the significance of the overall total number of trees containing the trajectory, and compares this test statistic under the random model in which the alterations of all trees are individually and independently permuted. Therefore, in addition to ignoring all weights and patient–tree relationships, each observed tree in the cohort is treated as an independent observation: this assumption ignores the correlations between the trees of each patient, due to the fact that they are alternative reconstructions of the same tumor evolution, inferred from the same sequencing data. Instead, MAESTRI only assumes mutual independence *among* patients, while treating the trees of one patient as alternative, thus correlated, inferred phylogenies of the same evolutionary process. Third, the two methods take different approaches to treating unresolved orderings between pairs of alterations, such as alterations reported in the same node of a tumor phylogeny. When such orderings are unknown in some of the trees, POTTR resolves them even if there is very limited evidence (in the phylogenetic trees of the patients) supporting one of the possible orderings. MAESTRI instead considers orderings only if they appear in the phylogenetic trees of patients. Our experimental evaluation shows that the choices of MAESTRI are crucial to report robust tumor trajectories.

## 3 Problem formulation

We first recall the single-tree setting defined in [33]. We then generalize the input to weighted sets of trees, define the expected support, and state the problem we focus on.

### 3.1 Trajectories and the single-tree setting

Let *A* be the set of genomic somatic alterations, and let [*n*] = {1, …, *n*} represent the *n* patients of a cohort. A *tumor tree T* = (*V*_*T*_, *E*_*T*_) is a rooted tree whose root carries no alteration, representing normal (germline) cells, and whose non-root nodes carry pairwise disjoint, non-empty sets of alterations; each node represents a clone and each alteration appears in at most one node. Given a tumor tree *T*, for alterations *a* and *b* in distinct nodes of *T*, we write *a ≺*_*T*_ *b* when the node of *a* lies on the path from the root to the node of *b*, and *a* ∥_*T*_ *b* when neither *a ≺*_*T*_ *b* nor *b ≺*_*T*_ *a*.

A *trajectory P* is a tumor tree on a subset of *A*. It prescribes, for every pair *a, b* of its alterations, exactly one of three relations: *ancestry*, when *a ≺*_P_ *b*, that is, *a* arises before *b*; *co-occurrence*, when *a* and *b* appear in the same node, so they arise in the same clone and their relative order is unknown; and *clonal exclusivity*, when *a* ∥_*P*_ *b*, that is, *a* and *b* lie in different branches and therefore never occur in the same cell. We say that *P* is *observed* in a tumor tree *T*, and write *P* ∈ *T*, when *T* contains all alterations of *P* and satisfies every pairwise relation that *P* prescribes. Given one tree *T*_*i*_ per patient, the *support* of P is the number 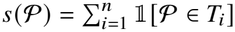 of trees in which *P* is observed. A trajectory is *maximal* when every extension of it, obtained by adding an alteration to one of its nodes or adding a new node, has strictly smaller support. Given a support threshold *σ* ∈ [1, *n*], the *frequent maximal trajectories* (FMT) problem asks for all maximal trajectories *P* with *s*(*P*) ≥ *σ*.

### 3.2 Uncertainty-aware generalization to sets of trees

In general, we are interested in the situation where patient *i* is associated with a set 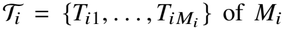 candidate trees over the same alteration set *A*_*i*_ ⊆ *A*. Each tree *T*_*i j*_ has a weight *w*_*i j*_ > 0 that reflects its plausibility, with 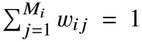 uniform weights *w*_*i j*_ = 1/*M*_*i*_ model equally plausible candidates. The cohort is the multiset *D* = {*T*_1_, …, *T*_*n*_}. The central patient-level quantity is the weight 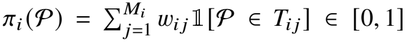 of the candidate trees of patient *i* in which *P* is observed. Note that when *M*_*i*_ = 1, *π*_*i*_ (*P*) is the binary indicator 𝟙[*P* ∈ *T*_*i*_] of the single-tree setting. Figure 2 shows why this graded score matters: selecting one tree per patient reports *P* as either present or absent, introducing substantial variability in the trajectory support. We obtain the expected support *s*^exp^(*P*), defined as follows, by aggregating all patient-level scores.

**Fig. 2.**
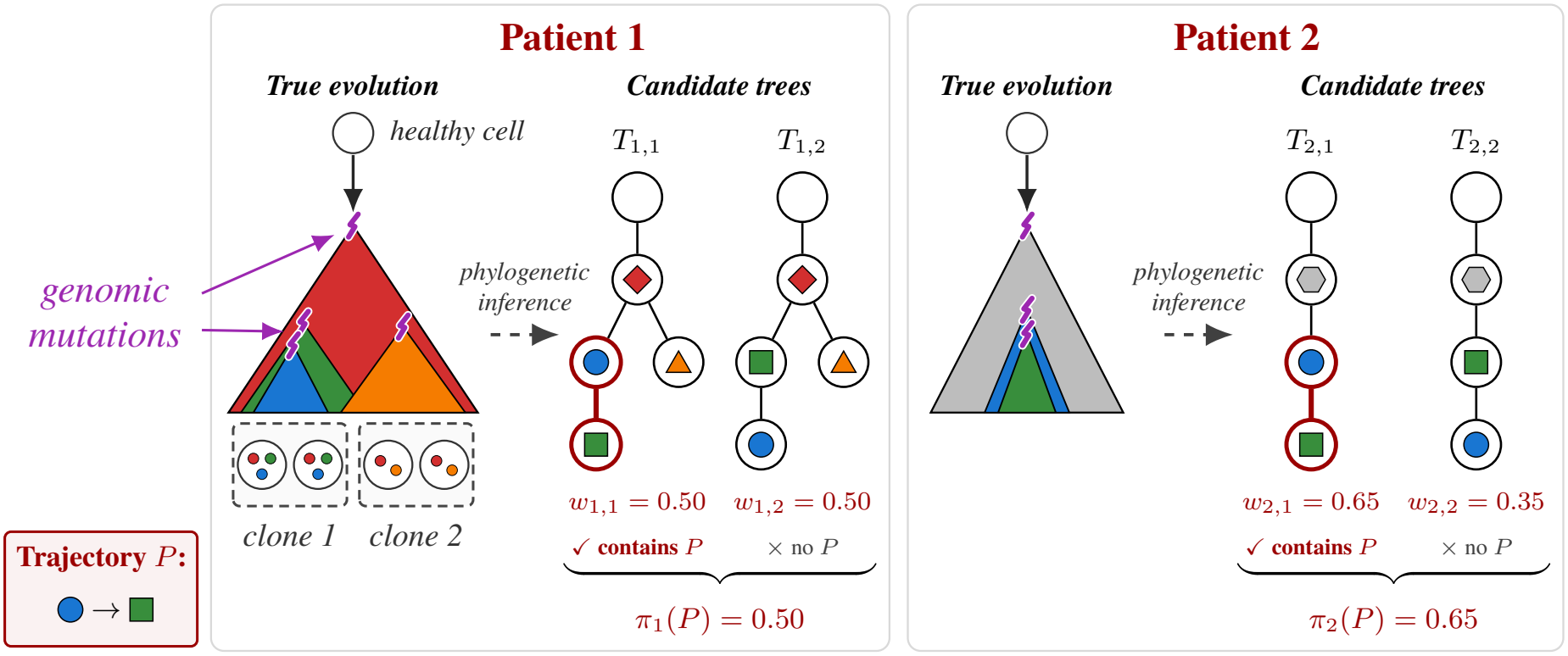
Example of a cohort of two patients, where each unobserved true evolution (left) is described by two plausible candidate trees (right), with weights *w*_*i j*_, inferred with a phylogeny reconstruction method. The trajectory *P* (boxed) is observed in some candidates (✓) and not in others (×). Committing to one tree per patient leads to misleading results; *P* may appear frequent, and may be reported as significant, depending on the selected tree for each patient. Instead, MAESTRI preserves the phylogeny inference uncertainty through its weighted support notion, and by evaluating the significance of frequent trajectories with a null model tailored to sets of correlated and weighted trees.

#### Definition 1

**(Expected support)**. *The* expected support *of a trajectory P in a cohort D is* 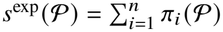.

If, for each patient *i*, we select one of its candidate trees *T*_*i j*_ with probability equal to its weight *w*_*i j*_, then *s*^exp^(*P*) is the *expected* number of patients whose selected tree supports *P*. We say that a trajectory *P* is *maximal* when *s*^exp^(*P*^′^) < *s*^exp^(*P*) for every proper extension *P*^′^ of *P*. We now define the problem we focus on.

#### Definition 2

**(Multi-Tree Frequent Maximal Trajectories (mFMT) problem)**.

Input: *a cohort D* = {*T*_1_, …, *T*_*n*_} *of weighted sets of trees and a support threshold σ* ∈ [1, *n*].

Output: *all maximal trajectories P with s*^exp^(*P*) ≥ *σ*.

When *M*_*i*_ = 1 for every patient, the expected support coincides with the support of the single-tree setting and the mFMT problem reduces to FMT.

## 4 MAESTRI

We now present MAESTRI, our algorithm to solve the mFMT problem. Given a threshold *σ*, MAESTRI finds all maximal trajectories *P* with *s*^exp^(*P*) ≥ *σ* and assesses the statistical significance of every trajectory it reports. MAESTRI proceeds in three steps (Fig. 1): it mines the frequent maximal trajectories (Section 4.1), it assigns each of them a *p*-value under a null model that respects the dependence among the candidate trees of a patient (Section 4.2), and it corrects for multiple testing (Section 4.3). Section 4.4 summarizes the whole procedure, and Section 4.5 generalizes it to a different support definition.

### 4.1 Mining frequent maximal trajectories

Similarly to MASTRO [33], we encode each tree *T* as the *transaction t* (i.e., set of items) of its labeled pairs: one item for each pair of alterations of *T*, labeled by the relation of the pair in *T*, that is, ancestry, co-occurrence in one node, or clonal exclusivity. A trajectory prescribes one relation for every pair of its alterations, so it corresponds to an itemset *A* with 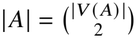, where *V* ( *A*) is the set of alterations that appear in at least one item of *A*, and *P* is observed in *T* exactly when its itemset is contained in *t*. In MAESTRI each candidate tree *T*_*i j*_ corresponds to a *weighted* transaction *t*_*i j*_ with weight *w*_*i j*_, and ∑_*j*_ *w*_*i j*_ = 1 for every *i* ∈ [*n*], so the total weight of the dataset is *n*. A weighted frequent itemset miner computes the frequency of an itemset *A* as

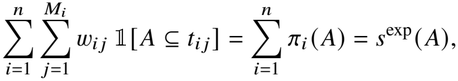

which is exactly the expected support of the corresponding trajectory. Therefore, we find all maximal trajectories with expected support at least the input threshold *σ* using weighted frequent itemset mining [18] followed by a *filter* to discard 1) sets of items that do not correspond to trajectories, that is, we discard itemsets *A* with 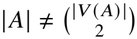 and 2) itemsets that are not maximal, as they are subsets of a set with the same expected support. The itemsets that are not filtered are the solutions of the mFMT problem. Our focus on maximal trajectories is motivated by Proposition 4 (in the Supplementary Material): every non-maximal trajectory has a maximal extension with the same expected support and no larger *p*-value under our null model (defined in the next section). Thus, maximal trajectories preserve the expected support while maximizing statistical significance.

### 4.2 A coherent null model

We are interested in finding trajectories whose frequency is due to a conserved ordering among their alterations, and not merely to the frequency of their alterations. In the single-tree setting, this is achieved in MASTRO by employing a null model that keeps the alterations of each tree and randomizes their placement; the null support is then a sum of independent Bernoulli variables, that is, a Poisson-binomial variable. With sets of trees this construction fails, because the score *π*_*i*_ (P) of a patient sums dependent indicators.

We extend the permutation null model of MASTRO to the sets-of-trees setting, where all candidate trees of patient *i* carry the same alteration set *A*_*i*_ and differ only in topology. The uncertainty we model is therefore in the correct topology, not in the alterations that the patient carries. Accordingly, a null realization for patient *i* is a single uniformly random permutation *γ*_*i*_ of *A*_*i*_, applied coherently to every candidate tree: we write 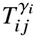 for the tree *T*_*i j*_ relabeled by *γ*_*i*_. Permutations of distinct patients are independent. The *null score* of patient *i* is 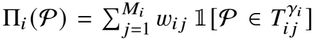, that is, the random counterpart of *π*_*i*_ (*P*). Unlike the single-tree setting, Π_*i*_ (*P*) is therefore not a Bernoulli variable, so the Poisson-binomial test does not apply and we compute the full distribution of Π_*i*_ (*P*).

#### Patient-level distribution

Fix a patient *i* and a trajectory *P*. For *J* ⊆ [*M*_*i*_], let 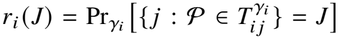 be the probability that *P* is observed in exactly the candidate trees indexed by *J*, and let 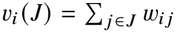 be their total weight. Then 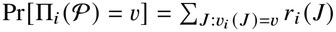, and all the dependence among the trees of patient *i* is captured by the coefficients *r*_*i*_ (*J*). Let *q*_*i*_ (*K*) be the probability that *P* is observed in all trees indexed by *K*. By inclusion-exclusion [40], *r*_*i*_ (*J*) = ∑_*K* ⊇*J*_ (−1) ^|*K*\*J* |^ *q*_*i*_ (*K*). In our implementation we compute the same coefficients by direct enumeration, which avoids the 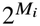 joint probabilities that inclusion-exclusion requires. A null realization restricted to *P* is an injective *placement h* of the alterations of *P* into *A*_*i*_, and all placements are equally likely. For each placement we compute the set *J*(*h*) of trees in which the placed alterations satisfy all relations of *P*, and we obtain *r*_*i*_ (*J*) as the fraction of placements with *J*(*h*) = *J*. This computation is exact; it is affordable when *M*_*i*_ is small, and for large *M*_*i*_ we estimate the distribution of Π_*i*_ (*P*) from *B* random permutations *γ*_*i*_. Section 10 of the Supplementary Material gives both the enumeration and the estimate in full.

#### Cross-patient convolution

The null counterpart of *s*^exp^(*P*) is 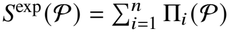. Since the permutations of distinct patients are independent, the distribution of *S*^exp^(*P*) is the convolution of the patient-level distributions. The weights are rational in practice, so we fix an integer *L*, the least common multiple of their denominators capped at 1000, and work with the integer-valued scores *Y*_*i*_ = [*L* Π_*i*_ (*P*)], where [*x*] is the integer nearest to *x*; *Y*_*i*_ = *L* Π_*i*_ (*P*) whenever *Lw*_*i j*_ is an integer for all *j*. Let 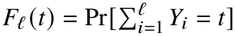, with *F*_0_(0) = 1. For *ℓ* = 1, …, *n, F_ℓ_* (*t*) = ∑_*u*_ Pr[*Y*_*ℓ*_ = *u*] *F*_ℓ−1_(*t* −*u*), where *u* ranges over the support of *Y*_*ℓ*_. The *p*-value of *P* is the upper tail

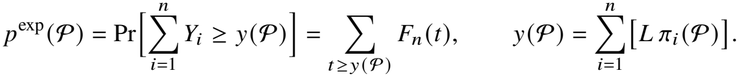

The convolution adds no approximation, so *p*^exp^(*P*) is exact whenever the patient-level distributions are exact; the rounding is applied identically to the observed and to the null scores, so the test remains exact for the rounded score. When *M*_*i*_ = 1 for every patient, the recursion for *F*_*ℓ*_ (*t*) coincides with the Poisson-binomial recursion [2].

### 4.3 Controlling false discoveries

MAESTRI tests every trajectory it mines, so it must correct for multiple testing. To do so, we build *m* resampled datasets *D*^(1)^, …, *D*^(*m*)^ under the global null hypothesis that no trajectory is conserved. Each resampled dataset draws, for each patient *i*, a single permutation of *A*_*i*_ and applies it to all trees of the patient, exactly as in Section 4.2. The dataset *D*^(*b*)^ thus keeps the patients, the number of trees of each patient, the weights, and the topologies of D, and permutes only the ordering information. We mine and test each *D*^(*b*)^ from scratch.

We use the resampled datasets in two procedures. To control the FWER we apply the WY procedure [43]: at level *α* it selects a corrected threshold 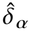 from the minimum *p*-values of the resampled datasets, and we report every trajectory *P* with 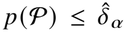. Resampled datasets often share the same minimum *p*-value, because a trajectory whose null distribution is computed exactly recurs with the same *p*-value across datasets that preserve the alteration set of every patient, so we take 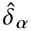 to be the largest minimum *t* such that at most ⌊*αm*⌋ of the *m* datasets have minimum at most *t*, which never splits a block of tied minima, and when even the smallest minimum is shared by more than ⌊*αm*⌋ datasets, we report the trajectories whose *p*-value lies strictly below it. The same resampled datasets also yield an estimate of the FDR [41], that is, the expected fraction of false discoveries among the reported trajectories: we compare, for each threshold *δ*, the number of trajectories that pass *δ* on the resampled datasets with the number that pass it on *D*. We focus on FWER control, which all the experiments of Section 5 use, and report the FDR estimates in Section 14 of the Supplementary Material. Section 11 of the Supplementary Material describes both estimators in full.

### 4.4 The algorithm

We now describe MAESTRI as a whole. MAESTRI takes as input a cohort D of weighted sets of trees (one set for each patient), a support threshold *σ*, a significance level *α* and a number *m* of resampled datasets. It first builds the weighted transactional dataset of Section 4.1, with one transaction per candidate tree, and mines the solutions of the mFMT problem with weighted LCM, the completeness filter and the maximality check. For each mined trajectory *P* it then computes the null distribution of Π_*i*_ (P) for every patient *i* that carries all the alterations of *P*, by enumerating the placements of *P* when this is affordable and by sampling *B* relabelings otherwise (Section 4.2). A patient that does not carry all of them has Π_*i*_ (*P*) = 0 under every relabeling and does not enter the convolution. MAESTRI convolves the patient-level distributions as described in Section 4.2, and obtains *p*^exp^(*P*) from the upper tail. It then builds the *m* resampled datasets of Section 4.3, each drawing one relabeling per patient and applying it to all the trees of that patient, mines and tests each of them in the same way, and keeps the minimum *p*-value of each. From these minima it computes the corrected threshold 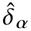 and the estimated FDR. Finally, it reports every trajectory P of D with 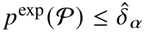.

### 4.5 The *θ*-consensus support

The expected support aggregates all evidence for a trajectory across patients, by summing the weights of all trees where the trajectory appears, including low-weight trees that may provide weak evidence. An analyst may instead be interested in considering a trajectory as appearing in a patient only if it appears in a high-weight subset of the patient’s trees. To this end, we extend MAESTRI to work with the following definition of support.

#### Definition 3

**(*θ*-consensus support)**. *Given a consensus threshold θ* ∈ (0, 1], *the θ*-consensus support *of a trajectory P in a cohort D is* 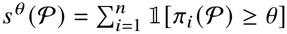.

With *θ* = 1 a patient counts only if all of its trees contain *P*; with *θ* = 0.5 a (weighted) majority suffices. A few erroneous candidates cannot push a patient over *θ*, so *s*^*θ*^ is robust to reconstruction noise. The same threshold, however, makes *s*^*θ*^ blind to a trajectory that is present in a small fraction of the trees of every patient. The *θ-consensus* variant of the mFMT problem replaces *s*^exp^ with *s*^*θ*^ in Definition 2, both in the threshold and in the definition of maximality.

For a threshold *σ*, let *FT*_exp_(*σ*) = {*P* : *s*^exp^(*P*) ≥ *σ*} and *FT* _*θ*_ (*σ*) = {*P* : *s*^*θ*^ (*P*) ≥ *σ*} be the two families of frequent trajectories. The *θ*-consensus family is contained in the expected-support family at a rescaled threshold.

#### Proposition 1.

*For every θ* ∈ (0, 1] *and every threshold σ, FT* _*θ*_ (*σ*) ⊆ *FT*_exp_(*θσ*).

At the same threshold, instead, neither family contains the other: Section 8 of the Supplementary Material gives, for every *θ* < 1, cohorts in which each family contains a trajectory that the other misses.

MAESTRI mines the *θ*-consensus trajectories by filtering the expected-support family mined at threshold ⌊*θσ*⌋, which by Proposition 1 contains every *θ*-frequent trajectory. It tests each trajectory by reducing each patient to the probability *β*_*i*_ (*P*) that Π_*i*_ (*P*) ≥ *θ*, computed from the same patient-level distributions, so that the null support is a Poisson-binomial variable, and the multiple-testing procedures of Section 4.3 apply unchanged. Section 9 of the Supplementary Material describes both steps in full.

## 5 Experimental evaluation

In this section we report our experimental assessment of our algorithm MAESTRI, focusing on the expected support. We first describe the data and the experimental setup (Section 5.1). We then use simulated data (Section 5.2) to evaluate the three key features that distinguish MAESTRI from previous methods that consider only single trees [33] or that consider sets of trees [24]: the use of the expected support, based on the tree weights; the null model based on the joint permutation of alterations for all the trees of a patient; not inferring an order among alterations when this is not observed in a tree. Moreover, we apply MAESTRI to real cancer data and compare it with MASTRO and POTTR (Section 5.3). Additional results and details on the experimental evaluation are available in the Supplementary Material.

### 5.1 Datasets and experimental setup

#### Cancer data

We analyzed two cancer datasets. The first one is a breast-cancer cohort, including 1315 patients and a total of 37,809 candidate trees reconstructed with SPRUCE [9] and analyzed in [20]. 871 patients have a single tumor phylogeny, while one patient has 6332 tumor phylogenies. The second one is the TRACERx non-small-cell lung-cancer cohort, with 394 patients and 469 phylogenetic trees inferred with CONIPHER [16]. Of these patients, 367 have a single tumor phylogeny, while one patient has 24 tumor phylogenies. For this dataset, we considered the same preprocessing as in POTTR, including only driver mutations and discarding trees that are duplicated after the removal of non-driver mutations. For both datasets we assign uniform weights to all the trees of a patient (i.e., *w*_*i j*_ = 1/*M*_*i*_), since the data do not report scores for the trees.

#### Baselines

We compared MAESTRI with several variants, in order to assess the features that distinguish it from previous methods MASTRO and POTTR. The first two variants, denoted by `PatientCounts` and `TreeCounts`, ignore the weights of the trees in the definition of the support of each trajectory: `PatientCounts` quantifies the support of a trajectory as the number of patients in which there is at least one tree containing it, similarly to the objective of POTTR; `TreeCounts` considers the support of a trajectory as the total number of trees in which it appears, regardless of patient-set memberships. This corresponds to the test statistic used by MASTRO (in the single-tree setting) and POTTR to quantify the significance of a trajectory. The third variant, denoted by `IndNull`, uses the expected support of MAESTRI but draws an independent relabeling for every tree of a patient, instead of one relabeling shared by all the trees of a patient as done by MAESTRI. Therefore, it ignores the correlation among orders in the trees of a patient. Moreover, we evaluate the combination of such variants: we denote by `PatientCountsIndNull` and `TreeCountsIndNull` the variants obtained from `PatientCounts` and `TreeCounts` joined with the independent null model of `IndNull`. We also compared MAESTRI with MASTRO and POTTR on real data.

#### Experimental setup

We implemented MAESTRI in Python, using weighted LCM [42] as a weighted frequent itemset miner at threshold *σ*. We ran all experiments on a node with two AMD EPYC 7282 processors and 503 GB of RAM. All parameters (e.g., the number of resampled datasets) for the assessment of the statistical significance are reported in the Supplementary Material. For MASTRO and POTTR we considered the same parameters discussed in their papers.

### 5.2 Results on simulated data

We use simulated data to assess the three key features of MAESTRI designed for the sets of trees setting. For each experiment, we first describe how the simulated datasets are constructed, and then present the results.

#### Impact of ignoring tree weights

In this simulation we compare MAESTRI with `PatientCounts`, `TreeCounts`, and their combination with `IndNull`; all such variants ignore the weights of the trees.

We first evaluate `PatientCounts` and `PatientCountsIndNull`; both of these variants count the number of patients in which the trajectory is found in at least one tree. We consider the following setting: we have a cohort of *N* patients, each with two trees that only contain the two alterations A and B. The first tree, with weight 1−1/*N*, carries the trajectory A *≺* B, while the second tree, with weight 1/*N*, carries B *≺* A. In this setting, as *N* grows the cohort strongly supports the trajectory A *≺* B, while B *≺* A is supported only by low weight trees. As *N* grows, MAESTRI correctly flags A *≺* B as both frequent (with any minimum support 1 < *σ* ≤ *N* − 1) and significant (*p*-value < 0.05). Instead, we observe that both `PatientCounts` and `PatientCountsIndNull` always report as frequent, with support *N*, both trajectories, thus they do not distinguish them; moreover, `PatientCounts` never reports either order as significant (as both *p*-values are 1), while, as *N* increases, `PatientCountsIndNull` considers both orders significant, including B *≺* A (with *p*-value (3/4) ^*N*^ for both).

We now evaluate `TreeCounts`. We consider simulated datasets where each tree contains two alterations A and B, with the following 101 patients: one patient holding *M* trees that carry A *≺* B; 100 patients holding one tree each including the opposite order B *≺* A. For any value of *M* we note that B *≺* A should be significant and A *≺* B should not. MAESTRI correctly reports B *≺* A as significant (*p*-value < 0.05) and A *≺* B as not significant, and its *p*-values do not change with *M*. In contrast, for `TreeCounts` the support of A *≺* B grows with *M*, and the *p*-value of B *≺* A is > 0.05 for *M* ≥ 44, so that neither order is significant. For `TreeCountsIndNull`, the *p*-value of B *≺* A is > 0.05 for *M* ≥ 78, while the *p*-value of A *≺* B is ≤ 0.05 for *M* ≥ 126 (Table 2 of the Supplementary Material). Overall, these results show that ignoring tree weights may lead to false positives and/or false negatives.

#### Impact of independently permuting trees in a patient

In this simulation we compare MAESTRI, which draws one relabeling of the alterations of a patient and applies it to all of its trees, with `IndNull`, `TreeCountsIndNull`, and `PatientCountsIndNull`, which draw an independent relabeling for every tree, as if the trees of a patient were independent observations. We consider the following dataset: 10 patients with *M* trees containing only A *≺* B; 90 patients with *M* copies of a tree where A and B are in different branches (and no other alteration is present). Note that the replication factor *M* does not impact the total evidence for any trajectory; therefore, a proper statistical assessment should not depend on *M*. In fact, for MAESTRI the *p*-value of A *≺* B does not depend on *M*. In contrast, for `IndNull` and `TreeCountsIndNull` it decreases with *M*, from 9.5 × 10^−7^ at *M* = 2 to 3.1 × 10^−151^ at *M* = 50, since the copies of a tree are counted as independent evidence (Table 3 of the Supplementary Material). The *p*-value of A *≺* B from `PatientCountsIndNull` converges to 1 as *M* increases. Overall, these results show that using independent permutations for the trees in a patient makes the *p*-value of a trajectory sensitive to the overall number of trees per patient, even if they all agree on the order among alterations in the trajectory.

#### Impact of ordering alterations in the same clone

In this simulation we compare MAESTRI, which preserves unknown orderings in the input phylogenies, with three new variants that differ in how they resolve such cases, i.e., in the way they order two alterations placed in the same clone. In this setting, we represent each patient with a single tree; therefore, we do not evaluate `PatientCounts`, `TreeCounts`, `IndNull`, and their combinations as they coincide with MAESTRI. We now describe the three variants we evaluate, which match design choices made in previous work. The lenient variant lets a pair of alterations in the same clone support both orders; the majority variant orders the pair as in the majority of the cohort; the `resolve-then-test` variant orders the pair as the trajectory under test before computing the null distribution, similarly to what is done by POTTR. We consider the following dataset: two patients with a tree containing A *≺* B; one patient with a tree containing B *≺* A; *N* patients with a tree where A and B are in the same clone, with a third alteration C before or after that clone. Since two alterations in the same clone provide no evidence about their order, neither should become significant when *N* increases. This is the behavior of MAESTRI, for which both *p*-values increase to 1, while the evidence of the *N* patients goes to the co-occurrence of A and B in the same clone. In contrast, the `lenient` variant makes both orders significant, the `majority` variant makes A *≺* B significant, and the `resolve-then-test` variant makes both orders significant at an even faster rate, with *p*-values down to 6.9 × 10^−18^ at *N* = 60 (Table 4 of the Supplementary Material). These results show that inferring an order among alterations that is not observed in a tree may lead to reporting trajectories as significant even when they are not supported by the data.

#### FWER assessment

In this experiment we compare MAESTRI with two variants to assess whether they control the FWER on data similar to real cohorts. We test `IndNull`, which represents the naïve adaptation of MASTRO’s null model to evaluate the significance of MAESTRI’s expected support, and `TreeCountsIndNull`, that is the test statistic used in the evaluation procedure employed by POTTR. We draw null datasets by permuting the alterations of each patient of TRACERx and of breast cancer: 1000 with one permutation per patient, applied to all of its trees, and 500 with one permutation per tree. On each dataset we mine the frequent trajectories with MAESTRI using *σ* = 2 or *σ* = 5, and compute their *p*-values with each variant. Note that any trajectory reported in output is a false discovery. Each variant calibrates its WY threshold on 250 datasets of its own null: MAESTRI uses the per-patient distribution, while `IndNull` and `TreeCountsIndNull` treat every tree as independent. We then measure the FWER as the fraction of per-patient datasets not used for correction on which each algorithm outputs at least one trajectory; we report the mean over 1000 random draws of the calibration datasets. The results are in Table 1. MAESTRI controls the error rate at the three levels of *α* on both cohorts. The variants `IndNull` and `TreeCountsIndNull` do not, as the empirical FWER significantly exceeds *α*. On (randomized) TRACERx, `IndNull` exceeds the nominal level by a factor of three to twelve, and `TreeCountsIndNull` reports a false discovery on four null datasets out of five. On (randomized) breast cancer at *σ* = 5, `IndNull` reports at least one significant result on more than 99% of the null datasets at every level, while `TreeCountsIndNull` reports at least one significant result on every one of them, at both support thresholds. This experiment confirms that treating the trees of each patient as independent observations may significantly inflate the statistical significance of the observed trajectories, even when multiple hypothesis testing is properly addressed.

**Table 1.** Empirical FWER of MAESTRI, IndNull, and TreeCountsIndNull.

| Cohort | Variant | *α* = 0.01 | *α* = 0.05 | *α* = 0.10 |
|---|---|---|---|---|
| TRACERx, *σ* = 5 | MAESTRI | 0.008 | 0.047 | 0.100 |
|  | IndNull | 0.121 | 0.284 | 0.381 |
|  | TreeCountsIndNull | 0.706 | 0.784 | 0.835 |
| Breast cancer, *σ* = 5 | MAESTRI | 0.008 | 0.048 | 0.100 |
|  | IndNull | 0.996 | 1.000 | 1.000 |
|  | TreeCountsIndNull | 1.000 | 1.000 | 1.000 |
| Breast cancer, *σ* = 2 | MAESTRI | 0.008 | 0.045 | 0.058 |
|  | IndNull | 1.000 | 1.000 | 1.000 |
|  | TreeCountsIndNull | 1.000 | 1.000 | 1.000 |

#### Statistical power assessment

Section 13.3 of the Supplementary Material also measures the power of MAESTRI on synthetic cohorts in which a trajectory is implanted in a fraction of the trees of some patients: for instance, with 10 patients that carry it in 30% of their trees, MAESTRI reports it in at least 97% of the cohorts. Due to space constraints, all details and results are in the Supplementary Material.

### 5.3 Results on cancer cohorts

We apply MAESTRI to two real cohorts and compare it with its variants as well as with MASTRO and POTTR. For MASTRO, since it requires one tree for each patient, we select one tree per patient uniformly at random. The statistical significance of its results is assessed using MASTRO’s permutation test (which permutes alterations in each tree maintaining the number of alterations in each node). Section 14 of the Supplementary Material reports detailed results.

#### Comparison with MAESTRI variants

We test the impact of discarding the weights of trees and of assuming independence among trees on TRACERx and breast cancer data. We focus our comparison on `TreeCounts`, which ignores all tree weights but preserves their dependence, `IndNull`, and `TreeCountsIndNull`, which represent, respectively, a direct adaptation of MASTRO’s null model to MAESTRI’s expected support, and the significance evaluation procedure used by POTTR. For TRACERx, with *α* = 0.05 and *σ* = 5, MAESTRI reports two trajectories: the co-occurrence of KRAS_M_ and STK11_N_ in one clone; and TP53_M_ *≺* UBR5_M_. `IndNull` reports four significant trajectories, while `TreeCountsIndNull` reports seven significant trajectories. We observed that every trajectory not reported by MAESTRI is mostly found in multiple trees of a *single* patient. For example, the trajectory representing the co-occurrence of KEAP1_M_ and STK11_N_ is supported by 32 trees from six patients, with 24 trees belonging to one patient: the *p*-value assigned by MAESTRI is above the significance threshold, while `IndNull` and `TreeCountsIndNull` report much lower *p*-values (1.7 × 10^−5^ and 1.2 × 10^−18^, respectively). Note that TRACERx is the cohort on which 367 of the 394 patients hold a single tree, but nonetheless the effect of choices not appropriate for the sets of trees setting (see Section 5.2) is already noticeable. For breast cancer data, MAESTRI reports 22 significant trajectories. `TreeCounts` instead reports 15 significant trajectories, 10 of which are reported by MAESTRI. The remaining 5 are due to overestimating the support of a trajectory, which inflates their significance; the 12 trajectories reported by MAESTRI but missed by `TreeCounts` are, on the contrary, due to overestimating the probability of observing a similar support in random datasets from the null, since a patient with many trees contributes as many units of support as its trees, and its trees are relabeled together. `IndNull` and `TreeCountsIndNull` instead report many more significant trajectories (115 and 218, respectively), as they inflate the significance of trajectories (as discussed in Section 5.2). These results show that the choices made by MAESTRI are crucial to avoid reporting inflated and unsupported trajectories.

#### Comparison with MASTRO

Since MASTRO depends on which tree it draws for patients with multiple trees, we ran it on ten independent samplings of the cancer cohort considered. For the breast cancer cohort, at FWER ≤ 0.05 MASTRO reports 17.2 ± 1.4 significant trajectories at *σ* = 5 and 7.9 ± 1.6 at *σ* = 2 (mean ± standard deviation over the samplings), whereas MAESTRI reports 22 and 21 significant trajectories, respectively. MAESTRI consistently recovers trajectories with independent support that MASTRO finds only in some of its tree samples. Of the 22 trajectories found by MAESTRI, 12 are reported by only some of the ten MASTRO samples, and eleven of these start from TP53. This ordering agrees with what is known about the evolution of breast cancer: TP53 mutations are typically among the earliest clonal events across cancer types [14], are among the mutations acquired before the most recent common ancestor of breast tumors [31], and tend to be clonally dominant in triple-negative breast cancers [37], while relapsed and metastatic tumors keep acquiring drivers that are absent from the primary tumor [44,3]. Two of these trajectories have direct support. For example, TP53 *≺* FAT1 ends with an alteration whose loss of function is linked to resistance to CDK4/6 inhibitors in estrogen receptor-positive breast cancer [28], consistent with its acquisition late in a cohort in which about half of the tumors were sampled after systemic therapy [34]. The trajectory CDH1 *≺* KMT2C starts from an alteration that is already present in most lobular carcinomas *in situ* [27] and ends with one that is enriched in hormone receptor-positive metastatic breast cancer [3] and whose loss promotes tumor growth under hormone deprivation [11]. These results show the high variance of the results of MASTRO if an arbitrary tree of a patient with multiple trees is selected, while instead MAESTRI is robust and identifies biologically meaningful trajectories.

On TRACERx, where 367 of the 394 patients hold a single tree, MAESTRI reports 2 trajectories at both *σ* = 2 and *σ* = 5. Over ten draws of the TRACERx cohort, MASTRO reports the same 2 trajectories as MAESTRI at both thresholds in every sampling. This overall agreement is expected given the low uncertainty of the TRACERx phylogenies: of the 394 patients, 367 have a single tree, and the ten MASTRO samples can differ only on the remaining ones. The trajectories themselves agree with what is known about the evolution of non-small-cell lung cancer (NSCLC). In TP53_M_ *≺* UBR5_M_, with expected support 11, a missense-like mutation in TP53 precedes one in UBR5. In early-stage NSCLC, TP53 driver mutations are almost always clonal, whereas drivers acquired later in evolution are frequent in genes involved in the response to and repair of DNA damage [22]. UBR5 is one of these genes: it encodes a HECT-domain E3 ubiquitin ligase that confines histone ubiquitylation to DNA double-strand breaks [17]. In TRACERx, a truncal TP53 mutation also makes subclonal APOBEC mutagenesis and subclonal whole-genome doubling more likely [10], consistent with early TP53 mutations opening the way to later diversification. The second trajectory, with expected support 14, places KRAS_M_ and STK11_N_ in the same node, so it records their co-occurrence rather than an order. This co-occurrence defines the KL subgroup of KRAS-mutant lung adenocarcinoma [38], which responds poorly to PD-1 blockade [39]. In mouse models, loss of Lkb1 cooperates with mutant Kras more strongly than loss of p53 or Ink4a/Arf, shortening tumor latency and increasing metastasis [23], and in human lung adenocarcinoma somatic STK11 alterations are mainly nonsense mutations [35], consistent with the nonsense-like STK11 mutation in this trajectory.

#### Comparison with POTTR

As previously discussed, the two methods differ in many aspects. POTTR searches for a trajectory of maximum *size* shared by at least *k* input trees of distinct patients (an NP-hard problem that it formulates as an integer linear program), whereas MAESTRI enumerates all maximal frequent trajectories of any size. While MAESTRI corrects for multiple hypothesis testing (since multiple trajectories are potential candidates to be reported in output), POTTR only reports the uncorrected *p*-value of trajectories. Moreover, in contrast to MAESTRI, POTTR 1) counts support over trees rather than over patients, 2) treats the trees of one patient as independent pieces of evidence when it assigns significance, and 3) resolves unknown orderings between pairs of alterations toward the order under test. See Section 5.2 for the potential impact of such choices.

We run POTTR for every *k* from 2 up to the last value at which it returns a pair of alterations, enumerating the optimal solutions of its ILP with a pool of 50,000 solutions and keeping those of maximum size, and we score each trajectory it outputs with both tests; MAESTRI runs at *σ* = 2 and FWER ≤ 0.05. Since POTTR did not complete for the full breast-cancer cohort of 37,809 candidate trees within ten hours (its conflict graph grows quadratically with the number of input trees; in contrast, MAESTRI terminates in less than 2 minutes at *σ* = 2), we compared using a *capped cohort*, which we obtain by keeping at most two distinct trees per patient, resulting in 1759 trees in all. For such a cohort, POTTR outputs 73 trajectories, 57 of which have a *p*-value below 0.05 with no multiple-hypothesis testing correction, while MAESTRI declares 13 trajectories significant. Of those 57, 8 are also significant for MAESTRI, while the other 49 are due to counting trees rather than patients, and to having no multiple hypothesis correction. The other 5 trajectories of MAESTRI are never output by POTTR, either because they do not have maximum size or because the enumeration of the optimal solutions is truncated. Section 14.2 of the Supplementary Material reports the full experiment. On TRACERx, POTTR outputs 100 trajectories, 83 of which have a *p*-value below 0.05 with no correction, while MAESTRI finds 2 significant trajectories. Of the 83 trajectories with *p*-value below 0.05 by POTTR, 2 are also significant for MAESTRI, and 74 of the other 81 rest on pairs observed in one clone and resolved toward the given trajectory. For example, the trajectory in which KEAP1_M_ and STK11_N_ co-occur and precede SMARCA4_M_ is present in two patients, but POTTR also counts it in an additional patient whose three alterations co-occur in the same clone. Moreover, POTTR considers all trees in which the trajectory appears or the three alterations co-occur, for a total of 28 trees. As a result, the *p*-value reported by POTTR is 1.1 × 10^−27^, against 0.015 for MAESTRI.

## 6 Conclusions

In this paper, we introduced MAESTRI, a method that discovers significantly conserved evolutionary trajectories from the set of candidate trees that phylogeny inference may return for each patient, instead of committing to one tree drawn from that set. MAESTRI aggregates the trees of a patient into a single score, and tests that score against a null model that relabels the alterations of a patient coherently across all of its trees, so that a patient contributes one observation independently of the number of its candidate trees. Our experimental evaluation shows that the design choices that separate MAESTRI from previous methods are needed for the robust identification of trajectories. Moreover, our analysis on two cancer cohorts shows that MAESTRI identifies meaningful trajectories by properly accounting for the uncertainty in the tumor phylogenetic inference represented by the presence of multiple trees for many patients.

