## Supplementary Material for "Uncertainty-Aware Discovery of Significant Evolutionary Trajectories in Tumor Multi-Phylogenies"

Department of Information Engineering, University of Padova, Padova, Italy
umberto.bianchin@phd.unipd.it, leonardo.pellegrina@unipd.it, fabio.vandin@unipd.it


#### 7 Proof of Proposition 1

We first prove Proposition 1.

*Proof (Proof of Proposition 1).* Let $\mathcal{P} \in FT_\theta(\sigma)$ and let $I = \{i : \pi_i(\mathcal{P}) \geq \theta\}$, so that $|I| = s^\theta(\mathcal{P}) \geq \sigma$. Since every $\pi_i(\mathcal{P})$ is non-negative, $s^{\text{exp}}(\mathcal{P}) \geq \sum_{i \in I} \pi_i(\mathcal{P}) \geq \theta\,|I| \geq \theta\sigma$. $\square$

#### 8 The two supports find different trajectories

This section proves the claim of Section 4.5 of the main paper that, at the same threshold, neither family of frequent trajectories contains the other.

**Proposition 2.** *For every $\theta \in (0, 1)$ and every integer threshold $\sigma \in [1, n]$, there are cohorts in which $FT_\theta(\sigma) \nsubseteq FT_{\text{exp}}(\sigma)$.*

*Proof.* Consider a cohort in which $\pi_i(\mathcal{P}) = \theta$ for $i \leq \sigma$ and $\pi_i(\mathcal{P}) = 0$ for $i > \sigma$; for rational $\theta$, uniform weights and a set of trees of which a fraction $\theta$ contains $\mathcal{P}$ realize it. Then $s^\theta(\mathcal{P}) = \sigma$, whereas $s^{\text{exp}}(\mathcal{P}) = \theta\sigma < \sigma$ because $\theta < 1$. $\square$

**Proposition 3.** *For every $\theta \in (0, 1)$ and every threshold $\sigma$, there are cohorts in which $FT_{\text{exp}}(\sigma) \nsubseteq FT_\theta(\sigma)$.*

*Proof.* Fix $\varepsilon \in (0, \theta)$ and consider a cohort of $n \geq \sigma/(\theta - \varepsilon)$ patients with $\pi_i(\mathcal{P}) = \theta - \varepsilon$ for every $i$. Then $s^{\text{exp}}(\mathcal{P}) = n(\theta - \varepsilon) \geq \sigma$, whereas no patient reaches $\theta$ and therefore $s^\theta(\mathcal{P}) = 0 < \sigma$. $\square$

Expected support therefore rewards trajectories that are widespread across the cohort, even when the evidence of each patient is weak. The $\theta$-consensus support, instead, rewards trajectories that are robust within each patient. Neither criterion dominates the other, and the choice depends on the application.

#### 9 Mining and testing the $\theta$-consensus support

This section details the two steps that Section 4.5 of the main paper summarizes.

*Mining.* The indicator in Definition 3 of the main paper is not linear in the weights, so weighted LCM cannot compute $s^\theta$ directly, and we mine in two stages. The candidate threshold is $\sigma_{\text{exp}} = \lfloor \theta\sigma \rfloor$. By Proposition 1 of the main paper, every $\theta$-frequent trajectory at threshold $\sigma$ is expected-frequent at $\theta\sigma$, so the expected-support family mined at $\sigma_{\text{exp}}$ misses no $\theta$-frequent trajectory; every threshold up to $\theta\sigma$ shares this guarantee, and no larger one does. We then compute $\pi_i(\mathcal{P})$ and $s^\theta(\mathcal{P})$ exactly for each candidate, keep those with $s^\theta(\mathcal{P}) \geq \sigma$, and apply the maximality check with respect to $s^\theta$. For $\theta = 1$ the candidate threshold equals $\sigma$ and no extra mining is needed.

*Testing.* Under the null, patient $i$ contributes to the $\theta$-consensus support when $\Pi_i(\mathcal{P}) \geq \theta$. This event has probability

$$\beta_i(\mathcal{P}) = \Pr[\Pi_i(\mathcal{P}) \geq \theta] = \sum_{J : v_i(J) \geq \theta} r_i(J), \tag{1}$$

which requires no computation beyond the coefficients $r_i(J)$ of the expected-support test. On the grid of Section 4.2 of the main paper we evaluate the event as $Y_i \geq L\theta$, which contains $\Pi_i(\mathcal{P}) \geq \theta$ whenever $L\theta$ is an integer, so the rounding can only increase $\beta_i(\mathcal{P})$ and hence $p^\theta(\mathcal{P})$. The indicators $\mathbb{1}[\Pi_i(\mathcal{P}) \geq \theta]$ are independent across patients, so the null counterpart $S^\theta(\mathcal{P})$ of $s^\theta(\mathcal{P})$ is a Poisson-binomial variable with parameters $\beta_1(\mathcal{P}), \ldots, \beta_n(\mathcal{P})$. The $p$-value $p^\theta(\mathcal{P}) = \Pr[S^\theta(\mathcal{P}) \geq s^\theta(\mathcal{P})]$ follows from the Poisson-binomial recursion [1]. The two tests share the patient-level distributions and differ in where they apply the threshold. The expected-support test keeps the full distribution of each patient and detects weak but consistent evidence across many patients. The $\theta$-consensus test reduces each patient to one bit and detects trajectories that most trees of many patients agree on. The two tests thus differ in the same way as the two supports (Propositions 2 and 3). One resampling loop serves both tests.

### 10 Computing the patient-level null distribution

This section details how MAESTRI computes the coefficients $r_i(J)$ of Section 4.2, that is, the probability that a trajectory $\mathcal{P}$ is observed in exactly the candidate trees indexed by $J \subseteq [M_i]$ under a single relabeling $\gamma_i$ of the alterations $\mathcal{A}_i$ of patient $i$. These coefficients determine the whole distribution of the null score $\Pi_i(\mathcal{P})$, and the two tests use nothing else about patient $i$.

#### 10.1 Enumeration of the placements

The definition of $r_i(J)$ through the joint probabilities $q_i(K)$ and inclusion-exclusion [10] is the most direct way to state the quantity, but it is not the most convenient way to compute it, since it requires the $2^{M_i}$ probabilities $q_i(K)$, and computing each of them requires counting the relabelings under which $\mathcal{P}$ is observed in all the trees indexed by $K$ at once. We therefore compute the same coefficients by enumerating the null realizations themselves.

Under the permutation null model, a relabeling $\gamma_i$ affects $\mathcal{P}$ only through the alterations it assigns to the nodes of $\mathcal{P}$. The relevant part of a null realization is therefore a *placement*, that is, an injective map $h$ from the alterations of $\mathcal{P}$ to $\mathcal{A}_i$, and every placement is equally likely, because $\gamma_i$ is uniform over the permutations of $\mathcal{A}_i$. There are $|\mathcal{A}_i|!/(|\mathcal{A}_i| - |V_{\mathcal{P}}|)!$ placements, where $V_{\mathcal{P}}$ is the set of alterations of $\mathcal{P}$. For a placement $h$, let

$$J(h) = \left\{ j \in [M_i] : h \text{ satisfies every pairwise relation of } \mathcal{P} \text{ in } T_{ij} \right\} \tag{2}$$

be the set of candidate trees in which the placed trajectory is observed. Since each realization corresponds to exactly one placement and all placements are equally likely,

$$r_i(J) = \frac{\left|\{h : J(h) = J\}\right|}{|\mathcal{A}_i|!/(|\mathcal{A}_i| - |V_{\mathcal{P}}|)!}, \tag{3}$$

so one pass over the placements, which records the set $J(h)$ of each of them in a histogram, yields all the coefficients at once. Each placement costs $O(|V_{\mathcal{P}}|^2)$ relation lookups per candidate tree, and the relations of a tree are precomputed once per patient. This construction and inclusion-exclusion describe the same distribution; they differ only in what they enumerate, the placements of $\mathcal{P}$ in the first case and the subsets of the candidate trees in the second.

#### 10.2 Monotonicity under support-preserving extensions

The following proposition motivates the focus on maximal trajectories, as discussed in Section 4.1. For a trajectory $\mathcal{P}$, let $Y_i(\mathcal{P})$ be its patient-level null random variable $Y_i$ as defined in Section 4.2.

**Proposition 4.** *Let $\mathcal{P}'$ be a proper extension of a trajectory $\mathcal{P}$ with $s^{\text{exp}}(\mathcal{P}') = s^{\text{exp}}(\mathcal{P})$. Then $p^{\text{exp}}(\mathcal{P}') \leq p^{\text{exp}}(\mathcal{P})$. Consequently, every non-maximal trajectory $\mathcal{P}$ has a maximal extension $\mathcal{P}'$ with the same expected support and $p^{\text{exp}}(\mathcal{P}') \leq p^{\text{exp}}(\mathcal{P})$.*

*Proof.* Couple the two null scores by using the same relabeling $\gamma_i$ for both trajectories in every patient $i$. Since $\mathcal{P}'$ extends $\mathcal{P}$, observing $\mathcal{P}'$ in a tree implies observing $\mathcal{P}$, so for every $i$, $j$ and $\gamma_i$,

$$\mathbb{1}[\mathcal{P}' \in T_{ij}^{\gamma_i}] \leq \mathbb{1}[\mathcal{P} \in T_{ij}^{\gamma_i}].$$

By the definitions of the patient-level scores, which are non-decreasing in each occurrence indicator, the coupled random variables satisfy $Y_i(\mathcal{P}') \leq Y_i(\mathcal{P})$ almost surely for every patient $i$. The same inclusion on the observed trees and the non-negative weights give $\pi_i(\mathcal{P}') \leq \pi_i(\mathcal{P})$ for every patient. Since the sums of these observed scores are equal by assumption, $\pi_i(\mathcal{P}') = \pi_i(\mathcal{P})$ for every $i$, and hence $y(\mathcal{P}') = y(\mathcal{P})$. Summing the coupled null variables gives $\sum_{i=1}^n Y_i(\mathcal{P}') \leq \sum_{i=1}^n Y_i(\mathcal{P})$ almost surely. Therefore, the upper-tail events satisfy

$$\left\{\sum_{i=1}^n Y_i(\mathcal{P}') \geq y(\mathcal{P}')\right\} \subseteq \left\{\sum_{i=1}^n Y_i(\mathcal{P}) \geq y(\mathcal{P})\right\}.$$

Taking probabilities and using the definition of the $p$-value yields

$$p^{\text{exp}}(\mathcal{P}') = \Pr\left[\sum_{i=1}^n Y_i(\mathcal{P}') \geq y(\mathcal{P}')\right] \leq \Pr\left[\sum_{i=1}^n Y_i(\mathcal{P}) \geq y(\mathcal{P})\right] = p^{\text{exp}}(\mathcal{P}).$$

Finally, if $\mathcal{P}$ is not maximal, then by definition it has a proper extension $\mathcal{P}'$ with $s^{\text{exp}}(\mathcal{P}') \geq s^{\text{exp}}(\mathcal{P})$; since $\pi_i(\mathcal{P}') \leq \pi_i(\mathcal{P})$ for every patient, as shown above for any extension, also $s^{\text{exp}}(\mathcal{P}') \leq s^{\text{exp}}(\mathcal{P})$, and therefore the two expected supports are equal. Repeating such extensions must terminate at a maximal trajectory because the alteration set is finite, and the inequality holds at every step. $\square$

At any fixed support threshold $\sigma$, the proposition implies that the minimum $p$-value over all frequent trajectories equals the minimum over the maximal frequent trajectories. The equality holds on the observed cohort and on every resampled dataset, so maximality filtering preserves the theoretical minima used by the Westfall-Young correction.

##### 10.3 Monte-Carlo estimation for large sets of trees

The enumeration above is exact, and its cost grows with the number of candidate trees of the patient, since every placement is tested against each of them. We therefore compute the distribution of $\Pi_i(\mathcal{P})$ exactly for the patients with at most $c$ candidate trees and at most $2 \cdot 10^6$ placements, and for the patients with at most $B$ placements, for which enumerating is cheaper than sampling, and estimate it for the others by drawing $B$ relabelings $\gamma_i$ uniformly at random and histogramming the resulting scores. The estimate enters the convolution in place of the exact distribution, and the $\theta$-consensus test reuses the same sample at no extra cost. When the distribution of at least one patient is estimated, we report the $p$-value $\tilde{p}$ of $\mathcal{P}$ as $(B\tilde{p} + 1)/(B + 1)$, the standard add-one correction, which keeps it strictly positive and never below $1/(B + 1)$. The values of $c$ and $B$ used in our experiments are reported in Section 12.

#### 11 Multiple hypothesis testing

This section details the two procedures that MAESTRI inherits from MASTRO [8] to correct for multiple hypothesis testing (Section 4.3). Both procedures use the $m$ resampled datasets $\mathcal{D}^{(1)}, \ldots, \mathcal{D}^{(m)}$, which follow the global null hypothesis that no trajectory is conserved. Let $MFT(\mathcal{D})$ be the set of maximal trajectories $\mathcal{P}$ with $s(\mathcal{P}) \geq \sigma$ on a dataset $\mathcal{D}$, for the chosen support $s \in \{s^{\text{exp}}, s^{\theta}\}$. Let $p(\mathcal{P})$ and $p^{(b)}(\mathcal{P})$ be the $p$-values of $\mathcal{P}$ on $\mathcal{D}$ and on $\mathcal{D}^{(b)}$, where $p$ is $p^{\text{exp}}$ or $p^{\theta}$ according to $s$. For a threshold $\delta$, we report the trajectories of $MFT(\mathcal{D})$ with $p$-value at most $\delta$.

##### 11.1 Family-wise error rate

The family-wise error rate (FWER) at threshold $\delta$ is the probability that the reported trajectories contain at least one false discovery. On a resampled dataset every reported trajectory is a false discovery, so threshold $\delta$ produces a false discovery on $\mathcal{D}^{(b)}$ exactly when the minimum $p$-value on $\mathcal{D}^{(b)}$ is at most $\delta$. The Westfall-Young procedure [12] estimates the FWER as the fraction of resampled datasets on which this event occurs:

$$\widetilde{\text{FWER}}(\delta) = \frac{1}{m} \sum_{b=1}^m \mathbb{1}\left[\min_{\mathcal{P} \in MFT(\mathcal{D}^{(b)})} p^{(b)}(\mathcal{P}) \leq \delta\right]. \tag{4}$$

The tilde marks an estimate of the FWER, as opposed to its true value. At level $\alpha$, the procedure selects the largest threshold whose estimated FWER does not exceed $\alpha$,

$$\hat{\delta}_{\alpha} = \max\{\delta : \widetilde{\mathrm{FWER}}(\delta) \leq \alpha\}, \tag{5}$$

and reports every $\mathcal{P} \in \mathit{MFT}(\mathcal{D})$ with $p(\mathcal{P}) \leq \hat{\delta}_{\alpha}$. The procedure works on the joint distribution of the $p$-values of each resampled dataset, so it adapts to the dependence among trajectories that share alterations. It is also asymptotically optimal under such dependence [7].

#### 11.2 False discovery rate

The false discovery rate (FDR) at threshold $\delta$ is the expected fraction of false discoveries among the reported trajectories, where the fraction is 0 when no trajectory is reported. Storey and Tibshirani [11] estimate the FDR by resampling and scale the estimate by the proportion of true null hypotheses among the tested ones. Following MASTRO, we bound this proportion by 1 instead of estimating it, which makes the estimate slightly conservative. Every trajectory that passes $\delta$ on $\mathcal{D}^{(b)}$ is a false discovery, so the average number of such trajectories over the resampled datasets estimates the number of false discoveries at $\delta$. Dividing it by the number of trajectories that pass $\delta$ on $\mathcal{D}$ gives

$$\widetilde{\mathrm{FDR}}(\delta) = \frac{1}{m} \sum_{b=1}^{m} \frac{\left|\{\mathcal{P} \in \mathit{MFT}(\mathcal{D}^{(b)}) : p^{(b)}(\mathcal{P}) \leq \delta\}\right|}{\max\left\{\left|\{\mathcal{P} \in \mathit{MFT}(\mathcal{D}) : p(\mathcal{P}) \leq \delta\}\right|, 1\right\}}, \tag{6}$$

where the maximum in the denominator avoids a division by zero when no trajectory of $\mathcal{D}$ passes $\delta$. Evaluating $\widetilde{\mathrm{FDR}}$ at the sorted $p$-values of $\mathcal{D}$ gives the estimated FDR of the $k$ most significant trajectories, for every $k$.

### 12 Experimental setup

This section completes Section 5.1 of the main paper. It describes the two cancer cohorts, the parameters of every experiment, and the variants and methods that we compare with MAESTRI.

*Breast cancer.* The candidate trees of the breast-cancer cohort were reconstructed with SPRUCE [2] by the authors of CloMu [5] from the MSK-IMPACT study of Razavi et al. [9], and we take them from the CloMu release. The analysis of CloMu additionally discards the patients with more than nine mutations and reports 1224 patients; the released sets precede this step, and applying the same cut to the 1315 released patients leaves exactly 1224 patients and 5621 candidate trees. We instead keep all 1315 patients. Two thirds of the patients have a single tree, while five patients hold more than half of all candidate trees, so the number of trees per patient is heavily right-skewed.

*TRACERx.* The TRACERx cohort comes from the TRACERx 421 study [3], whose trees were inferred with CONIPHER [4]. We build its trees with the preprocessing script released with POTTR [6]: it keeps only driver mutations, and retains only one copy of each tree of a patient after the removal of the other mutations. The only change is that we also encode the pairs of alterations on different branches. An alteration is a gene together with the class of its mutation, M (missense-like: missense, in-frame or splicing) or N (nonsense-like: stopgain or frameshift), so the same gene can carry two distinct alterations, e.g. $\mathrm{TP53_M}$ and $\mathrm{TP53_N}$. A trajectory requires each label to appear at most once in a tree, so an alteration that occurs in several clones of a tree is kept only at its first occurrence. The resulting cohort has 394 patients and 469 trees: 367 patients have a single tree, and the largest set has 24 trees.

*The $\theta$-consensus support.* The experiments of the main paper use only the expected support. In this Supplementary Material we also report the results of the $\theta$-consensus support of Definition 3 of the main paper, which counts a patient when the total weight of its trees that contain the trajectory is at least a consensus threshold $\theta$, and is tested as described in Section 9. We use $\theta = 1$, with which a patient counts only if all of its trees contain the trajectory, and $\theta = 0.5$, with which a weighted majority of its trees suffices. As $\theta$ tends to 0, a patient counts as soon as one of its trees contains the trajectory, which is the statistic “one tree suffices” of Table 3. The $\theta$-consensus support appears in the power experiments, in the error-control experiments and in the results on cancer data.

*Parameters.* In both cohorts the data do not score the candidate trees, so we assign uniform weights $w_{ij} = 1/M_i$. Unless stated otherwise we use $\sigma \in \{2, 5\}$ and $\theta \in \{0.5, 1.0\}$. We mine the $\theta$-consensus family with the two-stage filter of Section 9, at the threshold $\sigma_{\text{exp}} = \lfloor \theta\sigma \rfloor$ of Proposition 1 of the main paper, except at $\sigma = 2$ and $\theta = 0.5$, where mining at $\sigma_{\text{exp}} = 1$ is out of reach: there we mine at $\sigma_{\text{exp}} = 2$, and that family is complete only down to that threshold. We score each test on its own family, so that the observed and the null statistics refer to the same set of hypotheses.

We compute the patient-level null distribution of a patient $i$ exactly when $i$ has at most $c$ candidate trees and at most $P$ placements, with $c = 8$ and $P = 2 \cdot 10^6$ on breast cancer and $c = 24$, the largest number of trees of a TRACERx patient, and $P = 3 \cdot 10^6$ on TRACERx. For both datasets we also compute the null distribution exactly when the number of placements of a patient is at most $B$, so that enumerating them is cheaper than sampling; otherwise we estimate it from $B = 20{,}000$ random relabelings and report the estimated $p$-value with the add-one correction of Section 10.3. On the breast-cancer cohort, the patients with at most $c = 8$ candidate trees are exact except on trajectories of five or more alterations, where some of them require more than $2 \cdot 10^6$ placements (10 patients of breast cancer). Of the 97 patients of the breast-cancer cohort above that cutoff, 7.4% of it, all 97 are exact for a trajectory on two alterations, 96 on three and 83 on four. On TRACERx every patient-level distribution of trajectories with at most four alterations, the largest in the mined families, is exact; at five alterations two patients exceed the cap. On breast cancer at $\sigma = 2$ the floor $1/(B + 1) \approx 5.0 \times 10^{-5}$ lies above the threshold of the expected-support test, $4.6 \times 10^{-5}$, and of the $\theta$-consensus test at $\theta = 1$, $4.5 \times 10^{-5}$, so none of the 72 and 68 trajectories of these two families with an estimated patient-level distribution can be declared significant, and the counts of Table 8 at $\sigma = 2$ are conservative in this respect. The integer $L$ of the convolution of Section 4.2 of the main paper is 120 on TRACERx, where no rounding occurs, while on breast cancer it reaches the cap of 1000 and the scores of 140 of the 1315 patients are rounded to a grid of step $10^{-3}$.

The discovery experiments use $m = 2000$ resampled datasets on the breast-cancer cohort, twice the number shown sufficient in [8], and $m = 10{,}000$ on TRACERx. The error-control experiments use $m = 250$ on breast cancer and $m = 500$ on TRACERx, the power experiments $m = 500$, and the FWER assessment of the variants $m = 250$ for every variant; the simulations on the variants report uncorrected $p$-values and involve no resampled dataset. We use $B = 20{,}000$ in every experiment. In the power experiments every patient holds $M = 10$ trees and we raise the cutoff to $c = 10$, and in the controlled experiments with POTTR no patient holds more than 6 trees, so all patient-level distributions are exact there and $B$ plays no role.

*Variants and methods.* The variants of MAESTRI defined in Section 5.1 of the main paper share with MAESTRI the data, the mined family and the implementation, and differ only in the test; `TreeCountsIndNull` coincides with the single-tree method applied to the pool of all candidate trees, each tree treated as a patient of its own. In the simulation on alterations in the same clone, the `majority` variant recomputes the majority order on every null dataset, while the `resolve-then-test` variant resolves the pairs once, on the observed trees, and draws its null from the resolved trees. We run POTTR with its default settings in the controlled experiments and in the comparison of running times, and with the solution pool of its paper in the comparison on the cancer cohorts (Section 14.2).

### 13 Results on synthetic data

This section completes Section 5.2 of the main paper. We first report the simulations on the variants of MAESTRI and the controlled experiments with POTTR. We then measure the statistical power of the two tests of MAESTRI on implanted trajectories, and the error control of every method on null datasets derived from the real cohorts.

#### 13.1 Simulations on the variants of MAESTRI

Tables 2 to 4 report the uncorrected $p$-values of the simulations of Section 5.2 of the main paper, one table per design choice, in the same order. Throughout, $N$ denotes a number of patients and $M$ a number of trees. We computed every simulation over its whole grid: $N$ over the divisors of 100 for the evidence spread over the trees of a patient, $M = 1, \ldots, 200$ for the simulations on tree weights and on independently permuting the trees of a patient, $N = 1, \ldots, 100$ for the cohort of six chains per patient, and $N = 0, \ldots, 100$ for the simulation on alterations in the same clone. Every $p$-value is monotone in the parameter of its simulation, so each table shows four values of the parameter, and its caption gives the values at which each curve crosses 0.05.

*Evidence spread over the trees of a patient.* This simulation complements the one on independently permuting the trees of a patient in Section 5.2 of the main paper, and breaks the same two variants. As there, we compare MAESTRI, which draws one relabeling of the alterations of a patient and applies it to all of its trees, with `IndNull` and `TreeCountsIndNull`, which draw an independent relabeling for every tree. Every tree contains the two alterations A and B and no other alteration. We consider 100 patients: $N$ patients, each with $100/N$ identical trees containing $A \prec B$; the remaining $100 - N$ patients contain a single tree where A and B are in different branches. Each patient with $> 1$ trees provides the same evidence for $A \prec B$, so by increasing $N$ the significance of $A \prec B$ should increase. Indeed, this is the behavior for MAESTRI (and for `TreeCounts`, since all the patients holding $A \prec B$ have the same number of trees), while `IndNull` and `TreeCountsIndNull` both report the same $p$-value, $7.9 \times 10^{-31}$, independently of $N$ (first block of Table 2), since with independent relabelings the observed support is reached only when all 100 trees come out $A \prec B$, which has probability $2^{-100} \approx 7.9 \times 10^{-31}$ whatever $N$.

*Replicated trees, counting a patient when one tree suffices.* The first block of Table 3 reports the simulation on independently permuting the trees of a patient of Section 5.2 of the main paper, where 10 carriers hold a tree with $A \prec B$, 90 patients hold a tree with A and B in different branches, and every tree is replicated $M$ times. Besides the expected support, it reports a statistic that counts a patient when at least one of its trees contains the trajectory (rows “one tree suffices”), which is the $\theta$-consensus support for $\theta \to 0$. Under the independent null of `IndNull`, the two statistics move in opposite directions. With the expected support, the observed support is reached only when every copy of the tree of a carrier comes out $A \prec B$, which becomes less likely as $M$ grows, so the $p$-value falls with $M$. With one tree sufficing, a carrier counts as soon as one of its $M$ copies comes out $A \prec B$, which happens with probability $1 - 2^{-M}$, so the $p$-value $(1 - 2^{-M})^{10}$ grows with $M$, from 0.056 at $M = 2$ to 1.00 at $M = 50$. The same data therefore receive a $p$-value close to 0 or to 1 depending on $M$ and on the statistic, while MAESTRI and `TreeCounts` return $9.8 \times 10^{-4}$ for every $M$.

*Six chains per patient.* The second block of Table 3 considers a cohort whose data favour no order: each of the $N$ patients holds the six chains over three alterations A, B and C, one tree each, so every patient holds the chain $A \prec B \prec C$ in exactly one tree out of six. Under the null of MAESTRI, a relabeling shared by the six trees only permutes them among themselves, so every patient still holds the chain in one tree out of six, the observed data are what the null always produces, and MAESTRI returns $p = 1$ for every $N$. Under the independent null, instead, a patient holds the chain in at least one of its six trees only with probability $1 - (5/6)^6 \approx 0.67$. A statistic that counts a patient when one tree suffices observes all $N$ patients, which becomes increasingly unlikely as $N$ grows: the chain becomes significant from $N = 8$, and reaches $1.9 \times 10^{-18}$ at $N = 100$. With the expected support the two nulls have the same mean and differ only in their dependence, and `IndNull` and `TreeCountsIndNull` leave the chain between 0.52 and 0.62 for every $N$.

*Alterations in the same clone.* Table 4 details the simulation of the main paper on alterations placed in the same clone: two patients hold a tree with $A \prec B$, one patient holds a tree with $B \prec A$, and $N$ patients hold a tree with A and B in the same clone and C before or after it. Under a relabeling of $\{A, B, C\}$, the tree of one of these $N$ patients places A and B in the same clone with probability $1/3$ and A above B with probability $1/3$. For MAESTRI such a patient never supports $A \prec B$ in the data, but does so with probability $1/3$ under the null, so the support of $A \prec B$ stays at the two patients that carry it while the null mean grows with $N$, and its $p$-value tends to 1; the same holds for $B \prec A$. The `lenient` variant counts such a patient for both orders in the data, but only with probability $2/3$ under the null, so both orders become significant as $N$ grows. The `majority` variant orders the pair as $A \prec B$, the order of two patients against one, so it leaves $B \prec A$ at 1 but returns for $A \prec B$ the $p$-value of the `lenient` variant: the order of $N + 3$ patients is decided by three of them. The `resolve-then-test` variant goes furthest: it counts such a patient in the data as the `lenient` variant does, but after resolving the tree its relabelings support the order only with probability $1/2$, so both $p$-values fall faster than under the `lenient` variant. The evidence of the $N$ patients goes instead to the co-occurrence of A and B in one clone, which is what they carry, with $p$-value $(1/3)^N$ (third block of Table 4).

#### 13.2 Controlled experiments with POTTR

These experiments run POTTR with its default settings on small cohorts whose correct answer is known in advance, and score MAESTRI on the same trees under the per-patient null of Section 4.2 of the main paper. Each of them isolates one of the three differences between the two methods listed in Section 2 of the main paper: the selection of one tree per patient, the trees of a patient treated as independent observations, and the resolution of pairs of alterations placed in one clone.

**Table 2.** Uncorrected $p$-values on the cohort of the simulation on evidence spread over the trees of a patient (first cohort) and on the cohort of the simulation on tree weights of Section 5.2 of the main paper (second cohort), one row per variant. In the first cohort 100 trees carrying $A \prec B$ are spread over $N$ carriers, so a test that counts patients must weaken as $N$ decreases. In the second cohort one patient $P$ holding $M$ trees that carry $A \prec B$ faces 100 patients holding one tree each that carries $B \prec A$, so for every $M$ the order $B \prec A$ must stay significant and $A \prec B$ must not become significant. In the first cohort MAESTRI and `TreeCounts` are significant from $N = 5$. In the second cohort, over $M = 1, \ldots, 200$, `TreeCounts` is no longer significant on $B \prec A$ from $M = 44$, and `TreeCountsIndNull` is no longer significant on $B \prec A$ from $M = 78$ and is significant on $A \prec B$ from $M = 126$.

| | $p$-value of $A \prec B$, by carriers $N$ over which the 100 trees are spread | | | |
| --- | --- | --- | --- | --- |
| | $N = 1$ | $N = 4$ | $N = 10$ | $N = 100$ |
| MAESTRI | 0.50 | 0.063 | $9.8 \times 10^{-4}$ | $7.9 \times 10^{-31}$ |
| `TreeCounts` | 0.50 | 0.063 | $9.8 \times 10^{-4}$ | $7.9 \times 10^{-31}$ |
| `IndNull` | $7.9 \times 10^{-31}$ | $7.9 \times 10^{-31}$ | $7.9 \times 10^{-31}$ | $7.9 \times 10^{-31}$ |
| `TreeCountsIndNull` | $7.9 \times 10^{-31}$ | $7.9 \times 10^{-31}$ | $7.9 \times 10^{-31}$ | $7.9 \times 10^{-31}$ |
| | $p$-value of $B \prec A$, the order of the hundred patients, by trees $M$ of $P$ | | | |
| | $M = 10$ | $M = 50$ | $M = 100$ | $M = 200$ |
| MAESTRI | $4.0 \times 10^{-29}$ | $4.0 \times 10^{-29}$ | $4.0 \times 10^{-29}$ | $4.0 \times 10^{-29}$ |
| `TreeCounts` | $7.7 \times 10^{-18}$ | 0.27 | 0.50 | 0.50 |
| `IndNull` | $8.7 \times 10^{-31}$ | $7.9 \times 10^{-31}$ | $7.9 \times 10^{-31}$ | $7.9 \times 10^{-31}$ |
| `TreeCountsIndNull` | $4.0 \times 10^{-20}$ | $2.7 \times 10^{-5}$ | 0.53 | 1.00 |
| | $p$-value of $A \prec B$, the order of the single patient, by trees $M$ of $P$ | | | |
| | $M = 10$ | $M = 50$ | $M = 100$ | $M = 200$ |
| MAESTRI | 1.00 | 1.00 | 1.00 | 1.00 |
| `TreeCounts` | 1.00 | 0.77 | 0.50 | 0.50 |
| `IndNull` | 1.00 | 1.00 | 1.00 | 1.00 |
| `TreeCountsIndNull` | 1.00 | 1.00 | 0.53 | $4.0 \times 10^{-9}$ |

*A cohort with no supported order.* This experiment concerns the first difference, the selection of one tree per patient. We run POTTR on the cohort of six chains per patient described above, with $N = 10$ patients, whose data support no order. POTTR returns the full chain $A \prec B \prec C$ with support 10 trees and 10 patients, identically at $k \in \{2, 5, 8, 10\}$, because its ILP selects one tree per patient and every patient owns a tree realizing that chain. MAESTRI mines, at $\sigma = 2$, exactly the six ordered pairs, each with $s^{\text{exp}} = 5$, and not the full chain, whose expected support is $10/6 = 1.67$ and therefore below the threshold: the method reports the relations the cohort supports and declines the total order before any significance test is involved. Under the permutation null POTTR assigns the chain $p = 0.55$, against $p = 1.00$ for MAESTRI.

*Toy cohorts with replicated trees.* A further controlled experiment isolates the effect of counting trees instead of patients, by removing every other difference between the two methods. We build cohorts of $N = 10$ patients over two alterations in which each patient carries $M$ *identical* copies of its tree, so that every patient has a single distinct tree and $M$ counts replication alone: 8 patients carry the order $A \prec B$ and 2 the opposite order. We run the full POTTR pipeline, including the ILP, and then the expected-support test of MAESTRI on the same trees. Table 5 reports the resulting $p$-values under the permutation null. The two methods agree exactly at $M = 1$, which is the control: the divergence is produced by the replication alone. As $M$ grows the $p$-value of POTTR falls by seven orders of magnitude, while the expected-support test of MAESTRI returns the same value for every $M$, as it must, since replicating the tree of a patient adds no evidence. The second cohort of Table 5 varies the number of trees across patients, with 6 carriers holding $M$ copies and 4 non-carriers a single tree; the cohort is then a pure chance configuration, and the weights $1/M_i$ are what keep the expected support of MAESTRI, and with it the $p$-value, independent of $M$.

*Uncertainty that costs power.* The independence assumption does not only overstate evidence. When the trees of a patient disagree, it destroys it, and this experiment measures the loss. We build cohorts of 6 carriers, each described by a single tree containing $A \prec B$, together with $h$ uncertain patients whose two trees carry the two opposite orders; the ILP returns $A \prec B$ at $k = 6 + h$ for every $h$. An uncertain patient carries no information about the order: under a

**Table 3.** Uncorrected $p$-values on the cohort of the simulation on independently permuting the trees of a patient of Section 5.2 of the main paper (first cohort) and on the cohort of six chains per patient (second cohort), one row per variant and statistic. In the first cohort every tree of every patient is replicated $M$ times, which adds no evidence, so the $p$-value of $A \prec B$ must not move with $M$. In the second cohort every one of the $N$ patients holds the six chains over three alterations, which favors no order, so the $p$-value of $A \prec B \prec C$ must stay at 1. `TreeCountsIndNull` gives the same $p$-values as the `IndNull` with the expected support in both cohorts. The rows “one tree suffices” count a patient when at least one of its trees contains the trajectory. Over the whole grids, this statistic under `IndNull` is not significant from $M = 2$ in the first cohort, and is significant from $N = 8$ in the second cohort.

| | $p$-value of $A \prec B$, by copies $M$ of every tree of every patient | | | |
|---|---|---|---|---|
| | $M = 2$ | $M = 5$ | $M = 10$ | $M = 50$ |
| MAESTRI | $9.8 \times 10^{-4}$ | $9.8 \times 10^{-4}$ | $9.8 \times 10^{-4}$ | $9.8 \times 10^{-4}$ |
| `TreeCounts` | $9.8 \times 10^{-4}$ | $9.8 \times 10^{-4}$ | $9.8 \times 10^{-4}$ | $9.8 \times 10^{-4}$ |
| `IndNull`, expected support | $9.5 \times 10^{-7}$ | $8.9 \times 10^{-16}$ | $7.9 \times 10^{-31}$ | $3.1 \times 10^{-151}$ |
| `IndNull`, one tree suffices | 0.056 | 0.73 | 0.99 | 1.00 |
| `TreeCountsIndNull` | $9.5 \times 10^{-7}$ | $8.9 \times 10^{-16}$ | $7.9 \times 10^{-31}$ | $3.1 \times 10^{-151}$ |
| | $p$-value of $A \prec B \prec C$, by patients $N$ holding six chains each | | | |
| | $N = 2$ | $N = 10$ | $N = 20$ | $N = 100$ |
| MAESTRI | 1.00 | 1.00 | 1.00 | 1.00 |
| `TreeCounts` | 1.00 | 1.00 | 1.00 | 1.00 |
| `IndNull`, expected support | 0.62 | 0.55 | 0.54 | 0.52 |
| `IndNull`, one tree suffices | 0.44 | 0.017 | $2.9 \times 10^{-4}$ | $1.9 \times 10^{-18}$ |
| `TreeCountsIndNull` | 0.62 | 0.55 | 0.54 | 0.52 |

relabeling that is shared by its two trees, exactly one of the two orders is realized whatever the relabeling, so the patient contributes a constant to the null score. MAESTRI therefore returns 0.016 for every $h$, while POTTR, which reads the same patient as two independent trials, loses the trajectory as the uncertain patients accumulate: its $p$-value is 0.016, 0.105, 0.164, 0.231 and 0.295 at $h = 0, 5, 10, 20$ and $40$. The two agree at $h = 0$, which is again the control.

*Orders decided by a minority of trees.* POTTR resolves the order of a cluster, that is, of two alterations that a tree places in the same node, when some other selected tree orders them; this is a deliberate feature of the method, and the option `-rt` bounds how much evidence it requires. With the default settings, however, the conflict graph does not treat a cluster pair and a directed edge as a conflict, so a single ordered tree imposes its order on every selected tree that holds the two alterations in one node, and the same completion is applied to the supporting trees before their probabilities are computed, which is the resolve-then-test variant of Section 5.2 of the main paper. We run POTTR on the cohort of the simulation on alterations in the same clone of Section 5.2 of the main paper, so the correspondence is exact and not an analogy: at $N = 2$, 10 and 30, POTTR reproduces the $p$-values of the resolve-then-test variant in Table 4, and MAESTRI reproduces its own. As the cluster patients accumulate, the support of POTTR grows with them, from 2 at $N = 0$ to $N + 2$, and its $p$-value falls below 0.05 once five of them are present, while the support of MAESTRI stays at the two patients that actually carry the order. At $N = 30$ the order POTTR reports rests on two trees out of thirty-three, and neither its support nor its $p$-value records that.

#### 13.3 Statistical power on implanted trajectories

We measure the power of the two tests of MAESTRI on cohorts in which a trajectory $\mathcal{P}$, a chain of four alterations, is conserved by construction, with a strength that we control. A real cohort carries no ground truth, so we generate these cohorts from scratch, over alterations that exist only in the simulation.

Each cohort has 60 patients with $M = 10$ trees each, all chains, and every patient carries the four alterations of $\mathcal{P}$ and one or two background alterations. $N$ patients are *carriers*: $fM$ of their trees contain $\mathcal{P}$ in the implanted order, while the others, which we call *scrambled*, lay out the alterations of the patient in a uniformly random order. All the trees of the other patients are scrambled, so they contain $\mathcal{P}$ only by chance, with probability $1/4! = 1/24$: carriers and non-carriers differ only in the order of the alterations, not in their presence, and a cohort without carriers follows the per-patient null of Section 4.2 of the main paper exactly. Up to these chance occurrences, $s^{\text{exp}}(\mathcal{P}) \approx Nf$ and $s^{\theta}(\mathcal{P}) = N$ if $f \geq \theta$ and 0 otherwise. We use $N \in \{2, 3, 5, 10, 20, 30\}$, $f \in \{0.1, \ldots, 1.0\}$, $\sigma = 2$ and 200 cohorts per

**Table 4.** The four variants on the cohort with $N$ same-node patients, two patients carrying $A \prec B$ and one carrying $B \prec A$. The first two blocks report the uncorrected $p$-value of each order. Neither order is a genuine ancestral order of the $N$ same-node patients, so both $p$-values should stay away from significance. The third block reports the co-occurrence of A and B in one clone, which is what the $N$ patients carry; its $p$-value is $(1/3)^N$ and is the same for the four variants, which differ only in how they order a pair placed in one clone. Over $N = 0, \ldots, 100$, MAESTRI never makes an order significant, the `lenient` variant makes $A \prec B$ significant from $N = 8$ and $B \prec A$ from $N = 12$, the `majority` variant makes $A \prec B$ significant from $N = 8$, the `resolve-then-test` variant makes the two orders significant from $N = 5$ and $N = 8$, and the co-occurrence is significant from $N = 3$.

| | $p$-value of $A \prec B$, the order of the two patients | | | |
|---|---|---|---|---|
| | $N = 2$ | $N = 10$ | $N = 30$ | $N = 60$ |
| MAESTRI | 0.72 | 0.98 | 1.00 | 1.00 |
| `lenient` | 0.28 | $2.0 \times 10^{-2}$ | $1.2 \times 10^{-5}$ | $1.2 \times 10^{-10}$ |
| `majority` | 0.28 | $2.0 \times 10^{-2}$ | $1.2 \times 10^{-5}$ | $1.2 \times 10^{-10}$ |
| `resolve-then-test` | 0.19 | $1.7 \times 10^{-3}$ | $4.0 \times 10^{-9}$ | $6.9 \times 10^{-18}$ |
| | $p$-value of $B \prec A$, the order of the single patient | | | |
| | $N = 2$ | $N = 10$ | $N = 30$ | $N = 60$ |
| MAESTRI | 0.94 | 1.00 | 1.00 | 1.00 |
| `lenient` | 0.62 | $8.3 \times 10^{-2}$ | $1.1 \times 10^{-4}$ | $1.9 \times 10^{-9}$ |
| `majority` | 0.94 | 1.00 | 1.00 | 1.00 |
| `resolve-then-test` | 0.50 | $1.1 \times 10^{-2}$ | $6.5 \times 10^{-8}$ | $2.2 \times 10^{-16}$ |
| | $p$-value of the co-occurrence of A and B in one clone | | | |
| | $N = 2$ | $N = 10$ | $N = 30$ | $N = 60$ |
| All four variants | 0.11 | $1.7 \times 10^{-5}$ | $4.9 \times 10^{-15}$ | $2.4 \times 10^{-29}$ |

cell $(N, f)$, and the recall is the fraction of cohorts in which a trajectory containing $\mathcal{P}$ is significant at $\alpha = 0.05$. The Westfall-Young threshold is calibrated once per cell, on 500 resamples that relabel all the patients, carriers included.

The two tests behave as the design predicts (Fig. 3). The expected-support test is governed by the product $Nf$, regardless of how the evidence is distributed among patients: its recall is at least 0.97 from $f = 0.3$ at $N = 10$, from $f = 0.2$ at $N = 20$ and already at $f = 0.1$ at $N = 30$. With few carriers it has little power even when their trees agree: at $f = 1$ its recall is 0.245 with two carriers and 0.83 with three. The $\theta$-consensus test is instead governed by $f$ and needs few carriers: at $\theta = 1.0$ its recall is 1 at $f = 1$ for every carrier count, two included, and at $\theta = 0.5$ it is 1 once $f \geq 0.5$ from three carriers on, while with two carriers it falls at the highest consistencies, which we discuss below. Each step therefore sits exactly at $f = \theta$, with no rounding, since $fM$ is an integer: a carrier reaches $\pi_i = 0.5$ with five trees of ten and $\pi_i = 1$ only with all ten. At the largest $f$ below $\theta$, no carrier reaches $\theta$ with its chain trees alone, yet the recall of the $\theta$-consensus test is not zero, and it grows with $N$: at $\theta = 1.0$ and $f = 0.9$ it is 0 with two carriers and 0.375 with thirty, and at $\theta = 0.5$ and $f = 0.4$ it is 0.05 with two carriers and 0.995 with thirty. When no carrier is guaranteed to exceed $\theta$, a scrambled tree reproducing the implanted order by chance can push a carrier over the threshold, and the more carriers there are the more likely it is that enough of them do. The transition is softer at $\theta = 0.5$ because a carrier needs less luck: at $\theta = 1.0$ and $f = 0.9$ it holds one scrambled tree and that single tree must reproduce the order, while at $\theta = 0.5$ and $f = 0.4$ it holds six and one of them suffices.

With two carriers at $\theta = 0.5$ the recall drops from $f = 0.7$ on, to 0.29 at $f = 1$, although both carriers reach the consensus at every $f \geq 0.5$. What changes with $f$ is not the observed score but its null distribution. The permutation null relabels the alterations of each carrier at random, and with only five or six alterations a carrier admits few relabelings. When half of its trees are scrambled, almost no relabeling other than the implanted order is realized in half of them, so reaching the consensus by chance is rare. When all of its trees hold the same chain, a random order laid over them tends to be realized in many trees at once, and reaching the consensus by chance becomes much easier: the agreement among the trees of a carrier makes its consensus less surprising under the null. With two carriers this is enough to bring the $p$-value to the corrected threshold, while with a third carrier the null must reproduce the consensus in three patients at once, which is much rarer, and the recall is back to 1.

At $\theta = 1$ a non-carrier reaches $\pi_i = 1$ only if all ten of its scrambled trees agree on the relabeled order, so the resamples rarely yield a $\theta$-consensus trajectory, and in 13 of the 60 cells none of them does and the threshold accepts

**Table 5.** $p$-values on toy cohorts of $N = 10$ patients whose trees are exact replicas, under the permutation null. In the first cohort every patient holds $M$ copies of its own tree; in the second, the 6 carriers hold $M$ copies and the 4 other patients one tree each. The two methods coincide at $M = 1$.

| | $M = 1$ | $M = 2$ | $M = 3$ | $M = 5$ | $M = 10$ |
|---|---|---|---|---|---|
| 8 *patients* A $\prec$ B, 2 *patients* B $\prec$ A | | | | | |
| POTTR | 0.055 | $5.9 \times 10^{-3}$ | $7.2 \times 10^{-4}$ | $1.2 \times 10^{-5}$ | $5.6 \times 10^{-10}$ |
| MAESTRI | 0.055 | 0.055 | 0.055 | 0.055 | 0.055 |
| 6 *carriers with* $M$ *trees,* 4 *patients with one tree* | | | | | |
| POTTR | 0.38 | 0.038 | $2.2 \times 10^{-3}$ | $3.1 \times 10^{-6}$ | $3.7 \times 10^{-14}$ |
| MAESTRI | 0.38 | 0.38 | 0.38 | 0.38 | 0.38 |

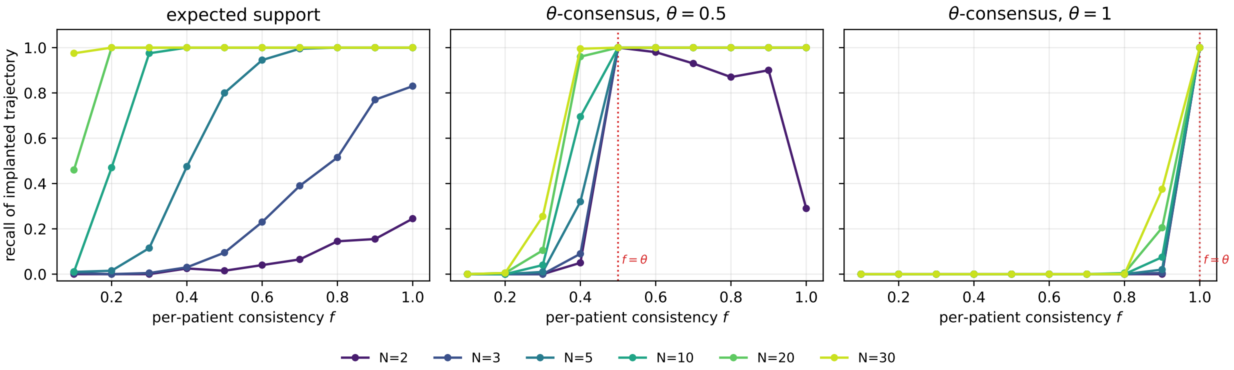


**Fig. 3.** Recall of the implanted trajectory $\mathcal{P}$ as a function of the per-patient consistency $f$, which moves in steps of 0.1, at a Westfall-Young level $\alpha = 0.05$ calibrated once per cell, over 200 trials per cell, with one curve per carrier count $N$. Left: the expected-support test, which does not depend on $\theta$; center: the $\theta$-consensus test at $\theta = 0.5$; right: at $\theta = 1.0$. The expected-support test is governed by the product $Nf$ and needs many carriers when $f$ is small; the $\theta$-consensus test recovers $\mathcal{P}$ once $f$ reaches $\theta$ (red dotted line) already with two carriers, with the transition softening as $N$ grows, since a larger carrier count makes trajectories below $\theta$ detectable as well. The dip at $N = 2$, $\theta = 0.5$ and $f \geq 0.7$ is discussed in the text.

every tested trajectory. Where the threshold is lower it never changes the outcome: in every trial in which $\mathcal{P}$ enters the $\theta$-maximal family at $\sigma = 2$ its $p$-value lies below the threshold of its cell, so the recall at $\theta = 1$ is the rate at which $\mathcal{P}$ enters that family.

The panels thus show at the level of power that each support finds what the other misses (Propositions 2 and 3): each test has full power against the alternative it is built for and little against the other. With two or three carriers whose trees agree, the $\theta$-consensus test recovers $\mathcal{P}$, at $\theta = 1$ always and at $\theta = 0.5$ from three carriers on, where the expected-support test reaches a recall of at most 0.83, and with 30 carriers whose trees mostly disagree, at $f \leq 0.3$, the expected-support test recovers it with recall at least 0.97 where the $\theta$-consensus test reaches at most 0.26. The choice between them is a choice of which notion of conservation to look for, not of which test is stronger. This complementarity is a property of the large consensus thresholds we test: as $\theta \to 0$ the consensus test approaches a plain count of the patients carrying $\mathcal{P}$ in any tree, and its behavior converges to that of expected support on diffuse signals.

##### 13.4 Error control on null datasets derived from the real cohorts

As in the FWER assessment of Section 5.2 of the main paper, we build null datasets by relabeling the alterations of each patient of a real cohort with one permutation, applied to all of its trees. A null dataset keeps the patients, the number of trees of each patient, the weights and the topologies of the cohort, and destroys any conservation across patients, so any trajectory reported on it is a false discovery. We first verify that the two tests of MAESTRI control the FWER, then show the $p$-values of the variants with quantile-quantile plots, and finally report what POTTR returns on such datasets.

*The two tests of MAESTRI.* The expected-support test of MAESTRI uses a null distribution obtained by convolving per-patient distributions whose parameters are in part estimated by sampling, and the $\theta$-consensus test truncates the same distributions. Neither construction inherits its error control from the single-tree test, so we verify it directly before reporting any discovery. We fix the Westfall-Young threshold on one pool of null cohorts and measure, on an independent pool, the fraction of cohorts producing at least one significant trajectory, averaging over repeated partitions of a pool of 500 null cohorts for breast cancer and 1000 for TRACERx. We run this check at $\sigma = 2$, the harder of the two thresholds because it produces the largest families and therefore the heaviest correction.

**Table 6.** Empirical family-wise error rate under the global null (mean ± standard deviation).

| Cohort | $\alpha$ | expected support | $\theta$-cons ($\theta$=0.5) | $\theta$-cons ($\theta$=1.0) |
|---|---|---|---|---|
| TRACERx | 0.01 | 0.009 ± 0.006 | 0.010 ± 0.007 | 0.009 ± 0.006 |
| | 0.05 | 0.050 ± 0.013 | 0.050 ± 0.013 | 0.050 ± 0.013 |
| | 0.10 | 0.100 ± 0.019 | 0.099 ± 0.019 | 0.099 ± 0.020 |
| Breast | 0.01 | 0.008 ± 0.009 | 0.007 ± 0.008 | 0.007 ± 0.009 |
| | 0.05 | 0.045 ± 0.014 | 0.049 ± 0.018 | 0.031 ± 0.008 |
| | 0.10 | 0.063 ± 0.037 | 0.075 ± 0.030 | 0.083 ± 0.045 |

On TRACERx the measured rate matches the nominal level for both tests and both consensus thresholds (Table 6). TRACERx, however, is close to single-tree, so it exercises the multi-tree setting only lightly. On breast cancer, where the convolution, the Monte-Carlo fallback and the $\theta$-truncation are all fully engaged, every measured rate stays below its nominal level, and one cell of each test is markedly conservative: the expected-support test reaches 0.063 at $\alpha = 0.10$ and the $\theta$-consensus test at $\theta = 1$ reaches 0.031 at $\alpha = 0.05$. The gap comes from the discreteness of the permutation null, which makes the null cohorts share their minimum $p$-value in blocks, and from the rule that never splits such a block. For the expected-support test, 31 of the 500 null cohorts share the minimum that sits at the tenth percentile, against four at $\alpha = 0.01$ and two at $\alpha = 0.05$; for the $\theta$-consensus test at $\theta = 1$, 32 of them share the minimum at the fifth percentile. Where such a block straddles the quantile the threshold steps back below the whole block, and the realized level falls well under the nominal one. A tied block can only push the threshold down, never up, so this effect loses power and never costs error control: it shows up at the levels where a large block of cohorts sits exactly on the quantile, and leaves the other levels untouched.

*The p-values of a single trajectory.* The quantile-quantile plots of Fig. 4 isolate the test of each variant, without mining and without multiple-testing correction. We fix one two-node trajectory $\mathrm{X} \prec \mathrm{Y}$ of the breast-cancer cohort at $\sigma = 5$, and compute its $p$-value on null datasets, in which the alterations of each patient are relabeled by one uniform permutation applied to all of its trees, so that the data satisfy the null model by construction. On each null dataset, every variant computes the $p$-value of $\mathrm{X} \prec \mathrm{Y}$ with its own statistic and its own null. A valid test returns uniform $p$-values on these datasets, or larger ones when the test is discrete, so its points lie on or below the diagonal; points above the diagonal are $p$-values smaller than they should be.

For a two-node trajectory only the patients that carry both X and Y contribute, and the relabeling of such a patient amounts to the uniformly random ordered pair $(u, v)$ of its alterations that takes the place of $(\mathrm{X}, \mathrm{Y})$: the patient then supports the trajectory in each of its trees that places $u$ before $v$. To compute these $p$-values, note that a null dataset is itself the cohort with every patient relabeled at random, and that the test relabels its patients once more. Composing two uniform relabelings gives again a uniform relabeling, so the null distribution that a variant uses is the same on every null dataset, and equal to the one it uses on the real cohort: only the observed statistic changes from one null dataset to another. We therefore compute the null distribution of each variant once, exactly, by convolving the patient-level distributions, and on each of the $10^6$ null datasets we only compute the observed statistic and read its $p$-value from that distribution. Nothing is estimated by sampling, so no Monte-Carlo floor appears in these plots.

Figure 4(a) shows the result on $\mathrm{TP53} \prec \mathrm{PIK3CA}$, which 156 patients carry over 13,495 candidate trees. A calibrated test returns uniform $p$-values and puts its points on the diagonal, and a discrete test puts them on or below it. MAESTRI and `TreeCounts` follow the diagonal over the whole range. The `IndNull` stays above it, because it treats the trees of one patient as independent evidence while the true null moves them together. `TreeCountsIndNull` returns a $p$-value

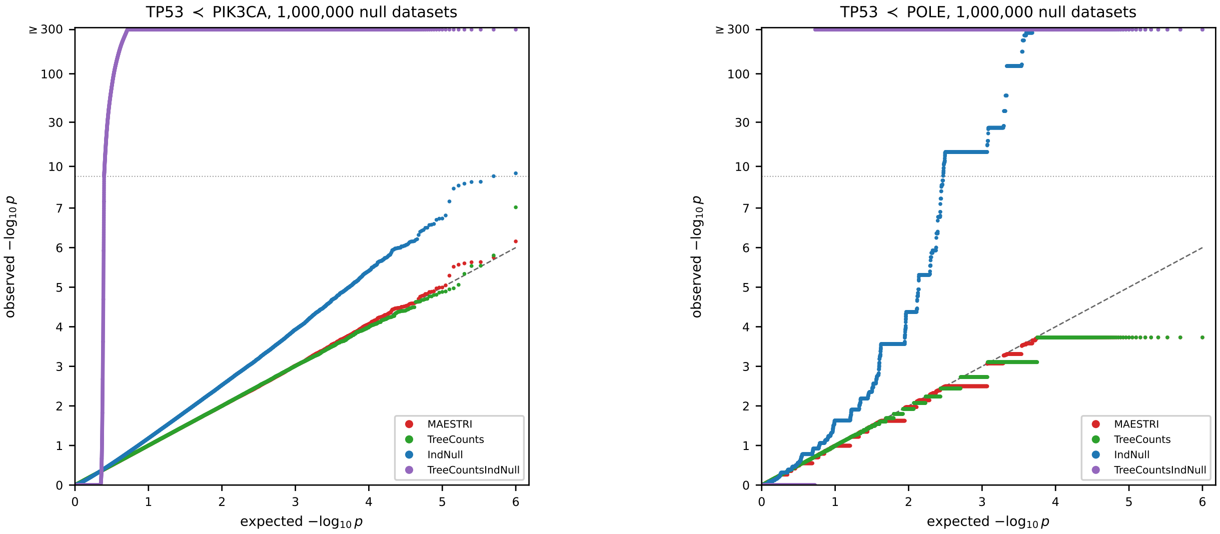



(a) (b)

**Fig. 4.** Quantile-quantile plots of the $p$-values that each variant assigns to a single trajectory of the breast-cancer cohort at $\sigma = 5$, on $10^6$ datasets drawn from the per-patient null: (a) TP53 $\prec$ PIK3CA, which 156 patients carry over 13,495 candidate trees; (b) TP53 $\prec$ POLE, which nine patients carry over 4188 trees, 4111 of which belong to one of them. Each variant scores its own statistic against its own null law, and every law is computed exactly, so no Monte-Carlo floor appears. A point above the dashed diagonal is a $p$-value smaller than its uniform quantile, that is, anti-conservative. The dotted horizontal line marks the point where the vertical axis stops being linear, and the top tick collects every $p$-value below $10^{-300}$, numerical zeros among them.

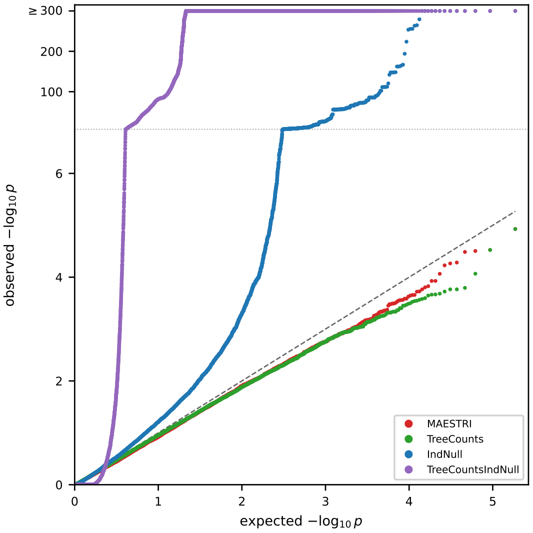



**Fig. 5.** Quantile-quantile plot of the $p$-values that each variant assigns to the 372 trajectories of the real breast-cancer family at $\sigma = 5$, rescored on 500 datasets drawn from the per-patient null, which gives 186,000 null $p$-values per variant and involves no selection. A point above the dashed diagonal is a $p$-value smaller than its uniform quantile, that is, anti-conservative. The dotted horizontal line is not a reference level but the point where the vertical axis stops being linear, and the top tick collects every $p$-value below $10^{-300}$, numerical zeros among them.

below $10^{-300}$ on 19% of the null datasets. On the real cohort the four tests return $1.5 \times 10^{-2}$, 0.31, $5.4 \times 10^{-3}$ and $3.5 \times 10^{-78}$ for this trajectory.

Figure 4(b) repeats the experiment on TP53 $\prec$ POLE, where the discreteness of the test is visible. Nine patients carry this trajectory, over 4188 trees, 4111 of which belong to a single patient. With nine carriers the smallest attainable $p$-value is about $1.9 \times 10^{-4}$, so MAESTRI and `TreeCounts` form a staircase below the diagonal. The reason is discreteness alone: with nine carriers the statistic takes few values, so the test is conservative. `TreeCounts` is calibrated on this trajectory as well, although one patient holds 4111 of the 4188 trees: the defect of that variant is in what it reports and not in its error rate. The `IndNull` exceeds the nominal level by a factor of 2.3 at the level 0.05 and of 730 at the level $10^{-5}$. `TreeCountsIndNull` returns only two kinds of $p$-value, $p$ close to one on 81% of the null datasets and $p$ below $10^{-300}$ on the remaining 19%, with nothing in between: its null treats more than four thousand trees as independent units, so its law concentrates in a narrow band around its mean, while under the true null the 4111 trees of the large patient move together. Whenever the pair drawn for that patient is an order that most of its trees hold, the statistic lands far above the band, and otherwise it lands below it.

*The p-values of the whole family.* Figure 5 repeats the analysis on all the 372 trajectories that MAESTRI mines on the breast-cancer cohort at $\sigma = 5$. We draw 500 null datasets as above, and on each of them we recount the support of these 372 trajectories and compute the $p$-value that each variant assigns to each of them, with its own statistic and its own null: this gives $372 \times 500 = 186{,}000$ null $p$-values per variant. The trajectories are fixed in advance, and not mined again on each null dataset, so their $p$-values are not selected for being small, and the points of a valid test lie on or below the diagonal. MAESTRI and `TreeCounts` stay below the diagonal over the whole range, as a discrete test must. `IndNull` and `TreeCountsIndNull` are above it for about half of their null $p$-values, and for the whole tail below the 10% quantile. Where a uniform $p$-value is $10^{-2}$ the `IndNull` returns $5.0 \times 10^{-4}$, and where it is $10^{-3}$ it returns $10^{-27}$. `TreeCountsIndNull` is already at $4.9 \times 10^{-7}$ where a uniform $p$-value is 0.25, and underflows to zero past the 5% quantile. The underflow is literal: under the `IndNull` the smallest $p$-value of the family is numerically zero on 30% of the per-patient null datasets, and under `TreeCountsIndNull` on every one of them.

*POTTR on null datasets.* This experiment asks what POTTR and MAESTRI report on data that contain no conserved trajectory, so that every reported trajectory is a false discovery. POTTR does not run on the full breast-cancer cohort, so we start from the capped cohort of Section 5.3 of the main paper and build ten null datasets from it, each relabeling the alterations of every patient with one uniform permutation applied to all of its trees. We run POTTR with its default settings at $k \in \{2, 3, 5, 8, 12, 17, 22, 29\}$: it returns six to eight trajectories per null dataset, 72 in all, and we test each of them with the test of POTTR and with MAESTRI.

POTTR applies no correction, and at 0.05 it calls 33 of the 72 trajectories significant. Seven of them have a $p$-value below $10^{-5}$, down to $4.1 \times 10^{-9}$: they are the trajectories that POTTR returns at $k = 2$, four or five alterations carried by two patients with two to four trees each, on which counting trees as independent observations matters most.

To account for the search, MAESTRI applies its Westfall-Young correction, here at $\sigma = 2$, where all 72 trajectories belong to the expected-support family, with $m = 2000$ resampled datasets. The ten null datasets are uniform relabelings of the same capped cohort, so they share the same resampling null and a single threshold, $1.98 \times 10^{-5}$ at $\alpha = 0.05$. MAESTRI reports no trajectory on any of the ten null datasets: its smallest $p$-value is 2.4 times the threshold.

### 14 Results on cancer data

This section completes Section 5.3 of the main paper. We first report the families mined on the two cohorts and the trajectories that survive the correction under both supports, and then the comparison with the variants of MAESTRI, with MASTRO and with POTTR.

#### 14.1 Discoveries and comparison with MASTRO

*Mined families.* Table 7 reports the size of the mined families. The $\theta$-consensus filter changes the family only marginally, while MASTRO, which mines one tree per patient, finds a slightly larger family on breast cancer.

**Table 7.** Number of maximal trajectories mined by each family. The MASTRO column is one random draw; we quantify its seed-to-seed variability in Table 10.

| Cohort | $\sigma$ | MASTRO | $FT_{\text{exp}}$ | $FT_{\theta=0.5}$ | $FT_{\theta=1.0}$ |
| --- | --- | --- | --- | --- | --- |
| Breast cancer | 2 | 2655 | 2354 | 2345 | 2299 |
| Breast cancer | 5 | 393 | 372 | 411 | 363 |
| TRACERx | 2 | 665 | 659 | 659 | 659 |
| TRACERx | 5 | 65 | 64 | 65 | 64 |

*Trajectories surviving the correction.* Table 8 reports, for each configuration, the number of trajectories declared significant at FWER $\leq 0.05$ and the largest top-$k$ set whose estimated FDR stays below 0.1 and 0.2. Since the estimated FDR is not monotone in $k$, we report as max-$k$ the largest $k$ before the curve first crosses the level, so that every prefix of the reported set also satisfies the bound. The support threshold determines the size of the family and therefore the weight of the correction: at $\sigma = 2$ the breast-cancer family exceeds 2000 candidates and the corrected threshold is stricter than at $\sigma = 5$, $4.60 \times 10^{-5}$ against $1.01 \times 10^{-4}$. The two significant sets almost coincide: the one at $\sigma = 2$ is the one at $\sigma = 5$ without CDH1 $\prec$ KMT2C, so lowering the threshold adds candidates that the correction then discards. The composition of each family explains the size of the FDR-admitted sets: roughly two thirds of the $\sigma = 5$ family survives FDR $\leq 0.2$ (232 of 372), whereas at $\sigma = 2$ about four percent does, 95 of 2354, because the sixfold larger family is dominated by low-support pairwise orders.

**Table 8.** Significant trajectories on the two cohorts. “exp” and “$\theta$-cons” denote the expected-support and $\theta$-consensus tests, each scored on its own family. The two criteria read different objects: the number of rejections depends on the corrected threshold, whereas max $k$ reads the estimated FDR curve and therefore responds to shifts of the $p$-values that never cross that threshold.

| | | | # sig. FWER $\leq 0.05$ | | max $k$, FDR $\leq 0.1$ | | max $k$, FDR $\leq 0.2$ | |
| --- | --- | --- | --- | --- | --- | --- | --- | --- |
| Cohort | $\sigma$ | $\theta$ | exp | $\theta$-cons | exp | $\theta$-cons | exp | $\theta$-cons |
| Breast | 2 | 0.5 | 21 | 9 | 71 | 58 | 95 | 69 |
| Breast | 2 | 1.0 | 21 | 13 | 71 | 56 | 95 | 81 |
| Breast | 5 | 0.5 | 22 | 18 | 169 | 153 | 232 | 239 |
| Breast | 5 | 1.0 | 22 | 22 | 169 | 172 | 232 | 234 |
| TRACERx | 2 | 0.5 | 2 | 2 | 8 | 8 | 18 | 18 |
| TRACERx | 2 | 1.0 | 2 | 2 | 8 | 8 | 18 | 18 |
| TRACERx | 5 | 0.5 | 2 | 2 | 13 | 15 | 20 | 24 |
| TRACERx | 5 | 1.0 | 2 | 2 | 13 | 13 | 20 | 21 |

*Expected support against $\theta$-consensus in practice.* Table 9 compares the two significant sets themselves, and not only their size. We first ask where Proposition 2 has room to show itself, that is, where a trajectory can be $\theta$-frequent without being expected-frequent. Six of the eight configurations leave it no room. The four rows at $\theta = 1$ fall under the inclusion of Proposition 1 of the main paper, which forces $FT_{\theta} \subseteq FT_{\text{exp}}$. On breast cancer at $\sigma = 2$ we mined the $\theta$ family out of the expected-support candidates at the same threshold, so one family contains the other by construction. On TRACERx at $\sigma = 2$ the two families are the same 659 trajectories. The two remaining configurations, both at $\sigma = 5$ and $\theta = 0.5$, do realize the direction of the proposition. On breast cancer the $\theta$ family holds 411 trajectories against 372, so 39 of them are $\theta$-frequent without being expected-frequent. On TRACERx the two supports disagree on one trajectory only, which has $s^{\theta} = 5$ against $s^{\text{exp}} = 4.75$ and is likewise not significant, with $p = 5.8 \times 10^{-3}$.

The trajectories significant only under expected support are diffuse signals: they are present in many patients but rarely reach the consensus threshold within any one of them, so the averaging accumulates them while the per-patient thresholding discards them. Their composition confirms this, since they are two-node orders involving the single most widely mutated alteration of the cohort. The trajectories significant only under $\theta$-consensus are of a different nature, and they are not a counterexample to the inclusion of Proposition 1 of the main paper: at $\sigma = 5$ all four of them, which appear at $\theta = 1.0$, belong to the expected-support family with $s^{\text{exp}} = s^{\theta}$ and sit just above the expected-support

**Table 9.** Overlap of the significant trajectory sets at FWER $\leq 0.05$ on breast cancer.

| Cohort | $\sigma$ | $\theta$ | exp | $\theta$-cons | both | only exp | only $\theta$ |
|---|---|---|---|---|---|---|---|
| Breast | 2 | 0.5 | 21 | 9 | 9 | 12 | 0 |
| Breast | 2 | 1.0 | 21 | 13 | 13 | 8 | 0 |
| Breast | 5 | 0.5 | 22 | 18 | 18 | 4 | 0 |
| Breast | 5 | 1.0 | 22 | 22 | 18 | 4 | 4 |

threshold, between 1.2 and 2.0 times its value, so the disagreement is produced by the two family-wise corrections, each computed over a different family, and not by the two notions of support.

*Comparison with the variants of MAESTRI.* On breast cancer at $\sigma = 5$, `IndNull` and `TreeCountsIndNull` report 115 and 218 of the 372 trajectories of the family. Their thresholds are calibrated under a null in which the trees of a patient are independent, while on the cohort the trees of a patient move together, so their $p$-values collapse far below those thresholds, as the quantile-quantile plots of Section 13.4 show on null datasets. `TreeCounts` controls the FWER, and its difference from MAESTRI is in how much a patient is worth: under `TreeCounts` a patient weighs as much as the number of candidate trees it received, which is a property of its reconstruction and not of its tumor. The clearest trajectory that `TreeCounts` misses is TP53 $\prec$ PTEN: 38 patients order TP53 first, in 157 trees, while one patient that carries both alterations but never the order holds 365 trees, more than twice as many as all of them together. Under `TreeCounts` the null therefore expects more ordered trees than the cohort observes, and the 38 patients are outweighed by the reconstructions of one. This is the situation that the simulation on tree weights of Section 5.2 of the main paper isolates, now on real data.

*Comparison with MASTRO.* Table 10 reports the ten samplings of MASTRO on both cohorts, for the mined family as well as for the significant set. On breast cancer both fluctuate with the draw, whereas on TRACERx, where 367 of the 394 patients hold a single tree, MASTRO reports the trajectories of MAESTRI in every draw.

**Table 10.** MASTRO over ten independent samplings (mean $\pm$ standard deviation) against MAESTRI, which draws no tree. “Significant” counts trajectories surviving the Westfall-Young correction at $\alpha = 0.05$, with the expected-support test for the MASTRO and MAESTRI (exp) columns. Every sampled patient holds a single tree, so every null distribution of the MASTRO family is computed exactly, except on breast cancer at $\sigma = 2$ for four to six trajectories of five or more alterations per sampling, whose estimated $p$-values stay above $3 \times 10^{-4}$, well above the corrected threshold.

| Cohort | Quantity | MASTRO | MAESTRI (exp) | MAESTRI ($\theta$=1) |
|---|---|---|---|---|
| Breast, $\sigma = 2$ | frequent | $2638 \pm 13$ | 2354 | 2299 |
| | significant | $7.9 \pm 1.6$ | 21 | 13 |
| Breast, $\sigma = 5$ | frequent | $393 \pm 2$ | 372 | 363 |
| | significant | $17.2 \pm 1.4$ | 22 | 22 |
| TRACERx, $\sigma = 2$ | frequent | $663.6 \pm 1.6$ | 659 | 659 |
| | significant | $2.0 \pm 0.0$ | 2 | 2 |
| TRACERx, $\sigma = 5$ | frequent | $64.7 \pm 0.5$ | 64 | 64 |
| | significant | $2.0 \pm 0.0$ | 2 | 2 |

*The trajectories of the two methods.* Figures 6 and 7 draw every trajectory that is significant on the breast-cancer cohort for MASTRO on at least one of its ten sampled trees, or for MAESTRI under at least one of its three supports. At $\sigma = 5$ every trajectory that MASTRO finds is also significant for MAESTRI, sixteen of the twenty-six depend on which tree MASTRO samples, and four of those are reported by no sample at all. At $\sigma = 2$ the two methods agree on fourteen trajectories, and the five that only MASTRO reports are branched or four-gene trajectories of support 2 to 3, each found on one or two samples, which do not reach $\sigma$ under the expected support of MAESTRI.

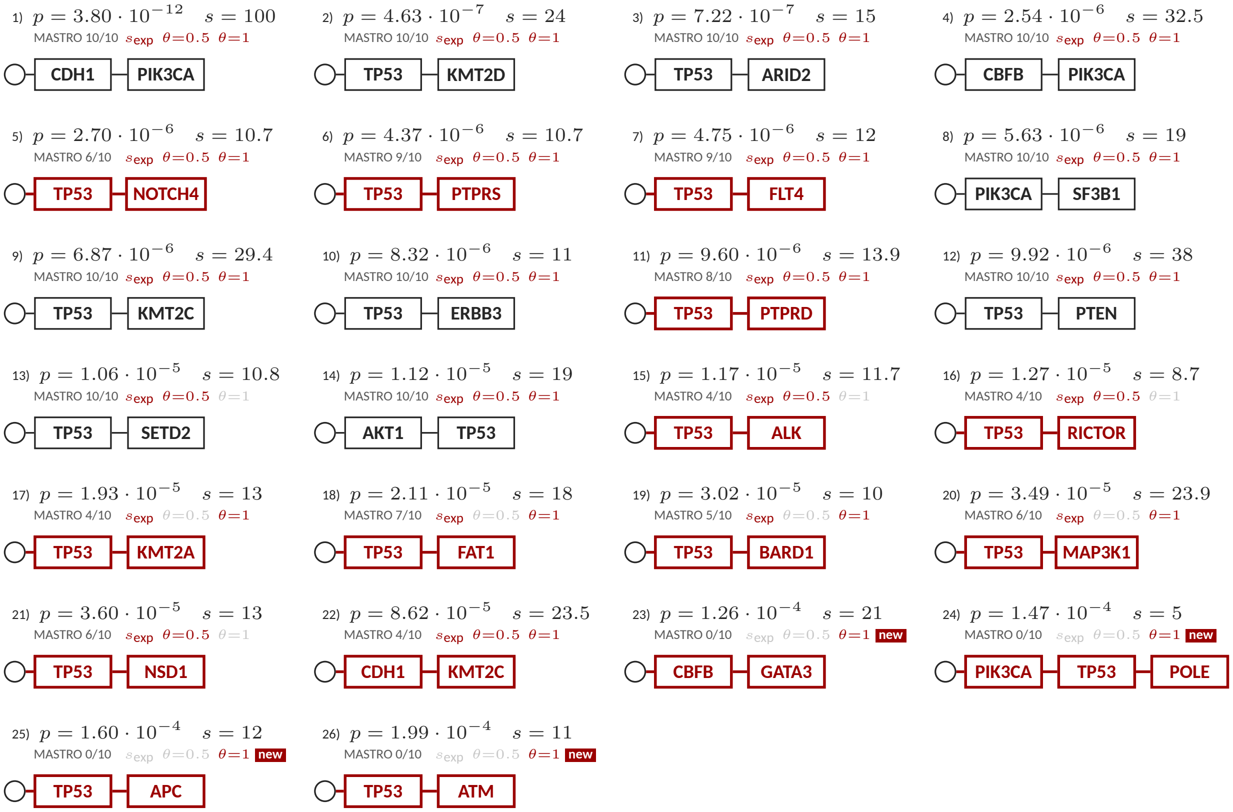



**Fig. 6.** The 26 trajectories that are significant on the breast-cancer cohort at $\sigma = 5$ and FWER $\leq 0.05$, for MASTRO on at least one of its ten sampled trees or for MAESTRI under at least one of its three supports. Each trajectory is drawn horizontally, with the root as a circle on the left and one box per alteration. The header of an entry gives its rank, the $p$-value $p^{\text{exp}}$ and the expected support $s^{\text{exp}}$ that MAESTRI assigns to it, and the entries are ranked by $p^{\text{exp}}$. The line below gives the number of the ten MASTRO samples in which the trajectory is significant, followed by one tag per support of MAESTRI, namely $s^{\text{exp}}$, $\theta = 0.5$ and $\theta = 1$, in bold when the trajectory is significant under that support and in light grey when it is not. A trajectory is drawn in red when MAESTRI reports it and fewer than ten MASTRO samples do, in black when MAESTRI and all ten samples report it, and in grey when only MASTRO reports it. The badge *new* marks a trajectory that MAESTRI reports and no MASTRO sample finds. Here MASTRO reports 22 trajectories over its ten samples, and MAESTRI reports 22 under $s^{\text{exp}}$, 18 at $\theta = 0.5$ and 22 at $\theta = 1$, 26 in all; the counts of Section 5.3 of the main paper refer to $s^{\text{exp}}$ alone. Sixteen entries are red and ten are black, and no entry is grey: every trajectory that MASTRO finds is also significant for MAESTRI, and four, marked *new*, are found by no sample of MASTRO.

*What the additional discoveries are.* The counts above do not compare the actual trajectories each method reports, so we look at the 22 that MAESTRI certifies on breast cancer at $\sigma = 5$ with the expected-support test at $\alpha = 0.05$, and at how often MASTRO reports them. Ten are reported in all ten draws and twelve in some draws only. Support is not what separates the two groups: TP53 $\prec$ KMT2A, which four draws report, is carried by 13 patients, and TP53 $\prec$ KMT2C, which all ten report, by 29. What decides the outcome is where the $p$-value of a trajectory falls with respect to the corrected threshold of its own draw. The $p$-value of the first ranges from 0.54 to 2.4 times that threshold, and the draws that report the trajectory are those in which the ratio falls below one, while the $p$-value of the second stays between 0.05 and 0.61 times it in every draw. Drawing one tree per patient changes the null distribution of every patient and the family over which the correction is computed, so a borderline trajectory lands on either side of the threshold according to the draw.

*What the $\theta$-consensus test adds.* At $\sigma = 5$ the $\theta$-consensus test at $\theta = 1$ certifies four trajectories that no draw of MASTRO reports: CBFB $\prec$ GATA3, PIK3CA $\prec$ TP53 $\prec$ POLE, TP53 $\prec$ APC and TP53 $\prec$ ATM. This may seem at odds with the definition of the test, since a patient whose trees all contain a trajectory also contains it in the tree that MASTRO draws. The observed supports are in fact equal: every patient that carries the alterations of these trajectories

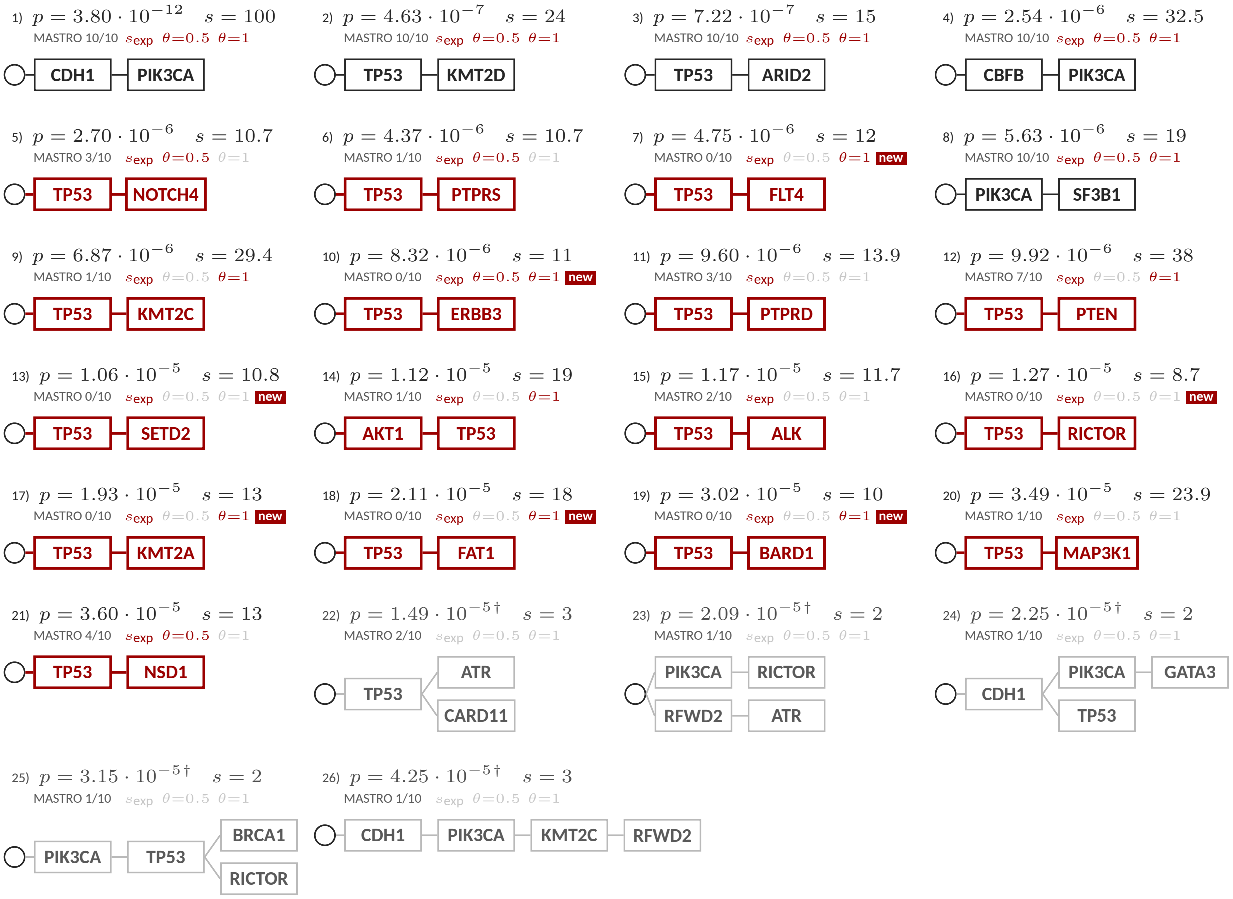


**Fig. 7.** The 26 trajectories that are significant on the breast-cancer cohort at $\sigma = 2$ and FWER $\leq 0.05$, for MASTRO on at least one of its ten sampled trees or for MAESTRI under at least one of its three supports. Results shown are analogous to Figure 6. A dagger marks a trajectory that is not in the family MAESTRI mines; the header of such an entry carries the $p$-value and the support of the best MASTRO sample instead, and these entries are ranked last. Here MASTRO reports 19 trajectories over its ten samples, and MAESTRI reports 21 under $s^{exp}$, 9 at $\theta = 0.5$ and 13 at $\theta = 1$, 21 in all, of which sixteen are red and five are black. The remaining five entries are grey and lie outside the family that MAESTRI mines: they are branched or four-gene trajectories of support 2 to 3, each found on one or two samples of MASTRO, which do not reach $\sigma$ under the expected support of MAESTRI. Seven of the red entries, marked as *new*, are found by no sample of MASTRO.

holds them in all of its trees or in none, so the $\theta$-consensus support, the expected support and the support of every draw coincide. What differs is how often chance alone reaches that support. Under the null, the relabeling of a patient replaces the alterations of the trajectory with alterations of that patient drawn at random, and the patient counts when its trees order the drawn alterations as the trajectory prescribes: for a draw it suffices that the one selected tree does, while the $\theta$-consensus test requires all of its trees to. The trees of a carrier agree on the trajectory itself, which is why they all contain it in the data, but they need not agree on the drawn alterations, and when they disagree the second event fails while the first may hold, so the second event is rarer than the first. Single-tree patients count with the same probability in both tests, but every multi-tree carrier is less likely to count by chance under the $\theta$-consensus test, and the same observed support is more surprising there. The carriers of these trajectories meet a stronger requirement than the one a draw checks, since all of their trees agree on the trajectory, and the $\theta$-consensus test credits this agreement, which a single drawn tree cannot see. The gap is largest for the trajectories whose carriers include patients with hundreds or thousands of trees.

#### 14.2 Comparison with POTTR

*Cohorts.* The capped cohort of Section 5.3 of the main paper keeps at most two distinct trees per patient. Its 1759 trees are 4.7% of the 37,809 candidates, with 871 patients contributing one tree and 444 contributing two, and the cap removes the entire right tail of the distribution of the number of candidate trees per patient, which reaches 6332. All comparisons below state the cohort they use.

*Setting.* We run POTTR as in its paper [6]: we enumerate the optimal solutions of its ILP with a pool of 50,000 solutions (Gurobi `PoolSearchMode=2`, pool gap $10^{-5}$), for every $k$ from 2 up to the last value at which a pair of alterations is returned, and we keep the solutions of maximum size, one trajectory per alteration set at each $k$. On TRACERx this gives $k \in \{2, \ldots, 35\}$ and 100 distinct trajectories. With these settings we recover the published results: 469 trees of 394 patients, a largest trajectory of five alterations at $k = 2$ and of two alterations from $k = 6$ and the last pair at $k = 35$. POTTR does not run on the full breast-cancer cohort, so there we use the capped cohort, with 73 distinct trajectories over $k \in \{2, \ldots, 101\}$. The pool fills up at every $k$ of both cohorts, so the enumeration is always truncated.

We score every trajectory that POTTR outputs twice. POTTR selects at most one tree per patient while solving the ILP, but it then counts the support of a trajectory over every input tree that embeds it, and its significance test receives those tree counts. The *POTTR p-value* is the permutation $p$-value of that test, read at 0.05 with no correction, as in the practice of POTTR. We use it instead of the independent-assignment $p$-value that POTTR prints by default, with which POTTR declares more trajectories significant, so this choice favors POTTR. The *MAESTRI p-value* is the expected-support $p$-value of the same trajectory, recomputed from its exact occurrences, with patients as units and the per-patient null. We call a trajectory significant for MAESTRI when this $p$-value lies below the Westfall-Young threshold of MAESTRI on the same cohort at $\sigma = 2$ and $\alpha = 0.05$, which is $5.68 \times 10^{-5}$ on TRACERx and $2.19 \times 10^{-5}$ on the capped cohort. On the capped cohort MAESTRI declares 13 trajectories significant: this set belongs to the capped cohort and is not the set of 21 trajectories of Table 8, which refers to the full cohort.

*What the two methods report.* Section 5.3 of the main paper reports how many of the trajectories output by POTTR each method declares significant. The two methods disagree in one direction only: no output of POTTR is significant for MAESTRI and not for POTTR, while 81 outputs on TRACERx and 49 on the capped cohort are significant for POTTR and not for MAESTRI. On the same trajectories, the $p$-value of POTTR is also the smaller of the two in most cases, 86 of the 100 outputs on TRACERx and 58 of the 73 on the capped cohort, by a median of 3.3 orders of magnitude on TRACERx and of 0.75 on the capped cohort. Figure 8 shows the two $p$-values of every output of POTTR.

*Why POTTR reports more.* The trajectories that only POTTR reports receive a larger frequency from it than from MAESTRI, for two reasons. First, POTTR orders a pair of alterations placed in one clone as the trajectory under test, as the `resolve-then-test` variant of Section 5.2 of the main paper does, so it counts patients that do not carry the trajectory. Second, it counts trees rather than patients, so a patient with several trees that contain the trajectory counts several times. On TRACERx, 48 of the 81 trajectories reported only by POTTR are affected by the first reason, 6 by the second, 26 by both, and one by neither. On the capped cohort no pair of alterations is placed in one clone, and 47 of the 49 are affected by the second reason, the other two by neither. On both cohorts, POTTR also applies no correction for multiple testing.

*Why POTTR misses trajectories.* POTTR never outputs five trajectories that MAESTRI declares significant on the capped cohort, for two reasons. The first is that POTTR returns only trajectories of maximum size at each $k$. This holds on the capped cohort for the trajectory in which PIK3CA precedes TP53, which precedes BRCA1 and RICTOR on two different branches: it has four alterations on two patients, while the maximum size at $k = 2$ is five alterations. The second reason is the truncation of the pool of optimal solutions. The trajectories AKT1 $\prec$ TP53, TP53 $\prec$ FLT4, TP53 $\prec$ PTPRS and TP53 $\prec$ NOTCH4 have maximum size at every $k$ from 9 up to the number of their patients, between 11 and 19, but the pool is full at each of these values and does not contain them. As a consequence, the output of POTTR is not stable in $k$ either: TP53 $\prec$ KMT2C, carried by 29 patients, is output only at $k = 25$, 28 and 29, and on TRACERx the co-occurrence of $\text{KRAS}_\text{M}$ and $\text{STK11}_\text{N}$ is output at every $k$ from 6 to 14 except $k = 9$.

*Running time.* We compare the running time of the two methods on cohorts derived from breast cancer by bounding the number of candidate trees per patient, since POTTR does not run on the full cohort. The main setup keeps all 1315 patients and truncates each of them to at most 10 candidate trees, which gives 2908 trees; we also report two smaller setups obtained with a cap of one and of two trees per patient, and one setup that removes the patients with

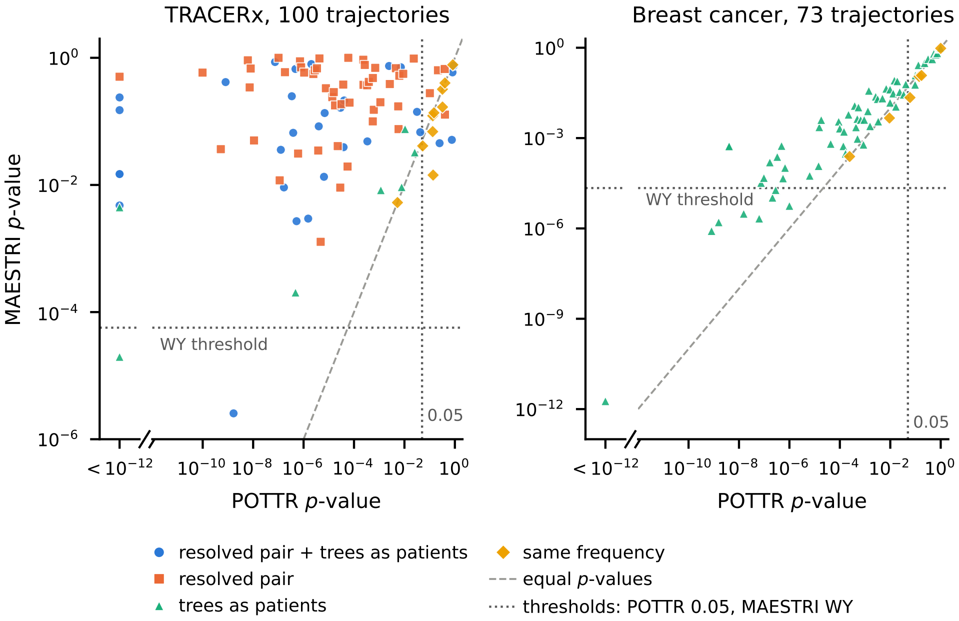


**Fig. 8.** The $p$-value of POTTR against that of MAESTRI for every trajectory that POTTR outputs, 100 on TRACERx and 73 on the capped breast-cancer cohort. The POTTR $p$-value is the uncorrected permutation $p$-value of its test on tree counts, and the MAESTRI $p$-value is the expected-support $p$-value of the same trajectory. The dotted lines mark the threshold 0.05 of POTTR and the Westfall-Young threshold of MAESTRI at $\alpha = 0.05$, so a trajectory is significant for POTTR on the left of the vertical line and for MAESTRI below the horizontal one, and the dashed line marks equal $p$-values. The marker gives the reason why POTTR assigns the trajectory a frequency different from that of MAESTRI: it orders a pair of alterations placed in one clone (resolved pair), it counts trees rather than patients (trees as patients), both, or neither (same frequency). The trajectories whose POTTR $p$-value is below $10^{-12}$, eight on TRACERx and one on the capped cohort, are drawn in the strip on the left of the break in the horizontal axis.

more than five candidate trees instead of truncating them, which leaves 1188 patients and 1729 trees. POTTR is run with its default settings, without the solution pool, with Gurobi 13.0.1 on 30 threads at $k \in \{2, 5, 10, 20, 50\}$, and MAESTRI serially at $\sigma \in \{2, 5\}$, each cohort alone on the node, and we run each configuration once. Table 11 reports the wall-clock times. On the main setup MAESTRI returns 2414 trajectories at $\sigma = 2$ in 67.8 s and 376 at $\sigma = 5$ in 0.149 s, while POTTR returns exactly one trajectory per value of $k$.

**Table 11.** Wall-clock running time on cohorts derived from breast cancer. “cap $N$” truncates every patient to at most $N$ candidate trees and keeps all patients; “drop 5” removes the patients with more than five candidate trees. Times are in seconds. POTTR runs on 30 threads, MAESTRI serially. Times cover the mining stage only: the significance test of POTTR is disabled and that of MAESTRI is not run.

| | | | MAESTRI | POTTR | | | | |
|---|---|---|---|---|---|---|---|---|
| Cohort | patients | trees | $\sigma = 2$ | $k = 2$ | $k = 5$ | $k = 10$ | $k = 20$ | $k = 50$ |
| cap 1 | 1315 | 1315 | 66.0 | 570 | 649 | 977 | 78 | 96 |
| cap 2 | 1315 | 1759 | 65.3 | 1160 | 1724 | 979 | 230 | 143 |
| cap 10 | 1315 | 2908 | 67.8 | 2930 | 1988 | 2168 | 1034 | 587 |
| drop 5 | 1188 | 1729 | 0.392 | 547 | 912 | 359 | 180 | 115 |

On TRACERx, which has 469 trees and is the scale at which POTTR was evaluated by its authors, both methods run comfortably and we also time POTTR on a single thread. Its total over $k \in \{2, 5, 10, 20, 50\}$ is 229.4 s on one thread and 113.4 s on thirty, against 0.121 s for MAESTRI at $\sigma = 2$ and 0.089 s at $\sigma = 5$.
